# Scalable identification of mutationally tolerant regions in 1,336 disease-associated genes

**DOI:** 10.64898/2026.12.04.770935

**Authors:** Mariam Benazouz, Abbye E. McEwen, Shawn Fayer, Jeremy Stone, Pankhuri Gupta, Alan F. Rubin, Sean D. Mooney, Douglas M. Fowler, Predrag Radivojac, Lea M. Starita

## Abstract

Approximately 90% of ClinVar missense variants are variants of uncertain significance (VUS); most are predicted to be benign, but accumulating sufficient benign evidence for reclassification remains challenging. Mutational hotspots are established pathogenic evidence, but coldspots—regions enriched for benign variation—remain underutilized. We present FROST (Find Regions Of Substitution Tolerance), a framework that uses a multivariate hidden Markov model to integrate four unsupervised predictive and evolutionary features and discover mutationally tolerant regions. FROST identified 2,729 coldspots across 1,336 disease-associated genes, capturing 15% of amino acid positions and 17% of VUS. Compared to other coldspot detection methods, FROST more strongly enriched for benign and functionally normal variants relative to pathogenic and functionally abnormal variants. Applied as strong benign evidence, coldspot membership reduced VUS in coldspots by 95% among ClinGen-curated variants and could resolve 85,929 VUS, 11% of all ClinVar VUS. FROST predictions are available on PredictMD.

---

AI has transformed our ability to model proteins from sequence alone. Models trained on evolutionary sequence data and protein structure, including AlphaMissense, ESM1b and EVE, now predict the effects of amino acid substitutions across the human proteome^1–3^. These variant effect predictors (VEPs) provide scores for nearly every possible single missense variant at a scale that experimental and clinical data cannot match. These predictions are usually interpreted one variant at a time, without considering how predicted mutational effects vary across the protein sequence. In particular, consistent differences in predicted mutational effects across neighboring residues may reveal regions with distinct tolerance to amino acid substitutions, providing information beyond individual variant predictions.

Mutational tolerance is not uniform along proteins: neighboring residues often exhibit similar effects to amino acid substitutions, and entire segments can be especially tolerant or intolerant of variation^4^. For example, mutational hotspots, regions enriched for pathogenic variation, have been characterized extensively^5–8^ and hotspot information is used as pathogenic evidence in variant classification (PM1)^9^. However, mutational coldspots, which are enriched for benign variation and depleted of pathogenic variation, remain largely unexplored. Coldspots were first formalized in *BRCA1* and *BRCA2* when decades of genetic test results showed that *BRCA1* exon 10 (formerly 11) and *BRCA2* exons 10 and 11 harbored abundant benign variation but no pathogenic missense variants^10^. As a result, these coldspots were incorporated into expert curation guidelines as strong benign evidence for these two genes^11^. Thus far, genome-wide coldspot detection approaches have relied on population allele frequencies, regional disease-risk estimates, or ClinVar classifications have shown mixed results due to sparse and unevenly distributed data^4,12,13^. In contrast, missense variant effect predictions are available for most variants, providing an opportunity to identify regions of mutational tolerance within genes without relying on sparse population or clinical data.

Identifying coldspots genome-wide addresses an important gap in clinical genetics by providing much-needed evidence to classify variants discovered in clinical testing. Approximately 90% of missense variants in ClinVar are variants of uncertain significance (VUS), which cannot inform clinical decisions, establish molecular diagnoses, and guide patient management^14^. In clinical practice, approximately one in three multigene panel tests yields a VUS, often leaving patients and clinicians without actionable information^15^. Moreover, benign variant classifications benefit patients by reducing the number of candidate variants laboratories must review, accelerating the path to a molecular diagnosis. Benign classifications also serve as essential controls for evaluating and interpreting other forms of variant evidence, such as computational predictions and functional assays^9,16^. As most VUS are expected to be benign, a reliable source of benign evidence would substantially advance their resolution.

Here we present FROST (Find Regions Of Substitution Tolerance), a multivariate hidden Markov model (mvHMM) that integrates AI-based variant effect predictions and evolutionary constraint to identify regions of mutational tolerance. FROST learns the signature of the *BRCA1* coldspot using four features (AlphaMissense, ESM1b, EVE, and phyloP)^1–3,17^ and applies this signature across disease-associated genes without explicitly relying on ClinVar classifications or population allele frequencies. Across 1,336 disease-associated genes, FROST identifies 2,729 coldspots spanning 15% of amino acid positions. These regions are strongly enriched for benign and functionally normal variants, outperform existing approaches, and provide strong benign evidence that could resolve 11% of all ClinVar missense VUS.

## Results

### Identifying an optimal approach for detecting coldspots

The *BRCA1* coldspot, encoded by exon 10 (formerly exon 11), is depleted of pathogenic variants and enriched for benign variants^10,11^ (**Fig. 1a**). While it would be ideal to identify coldspots in other genes using clinical labels, 96.7% of disease-associated genes have fewer classified missense variants than *BRCA1*, and 31.5% have fewer than 10. However, the *BRCA1* coldspot is also marked by contiguous low scores from unsupervised VEPs and low evolutionary constraint (**Fig. 1b**), which are available for nearly all genes.

**Fig. 1:**
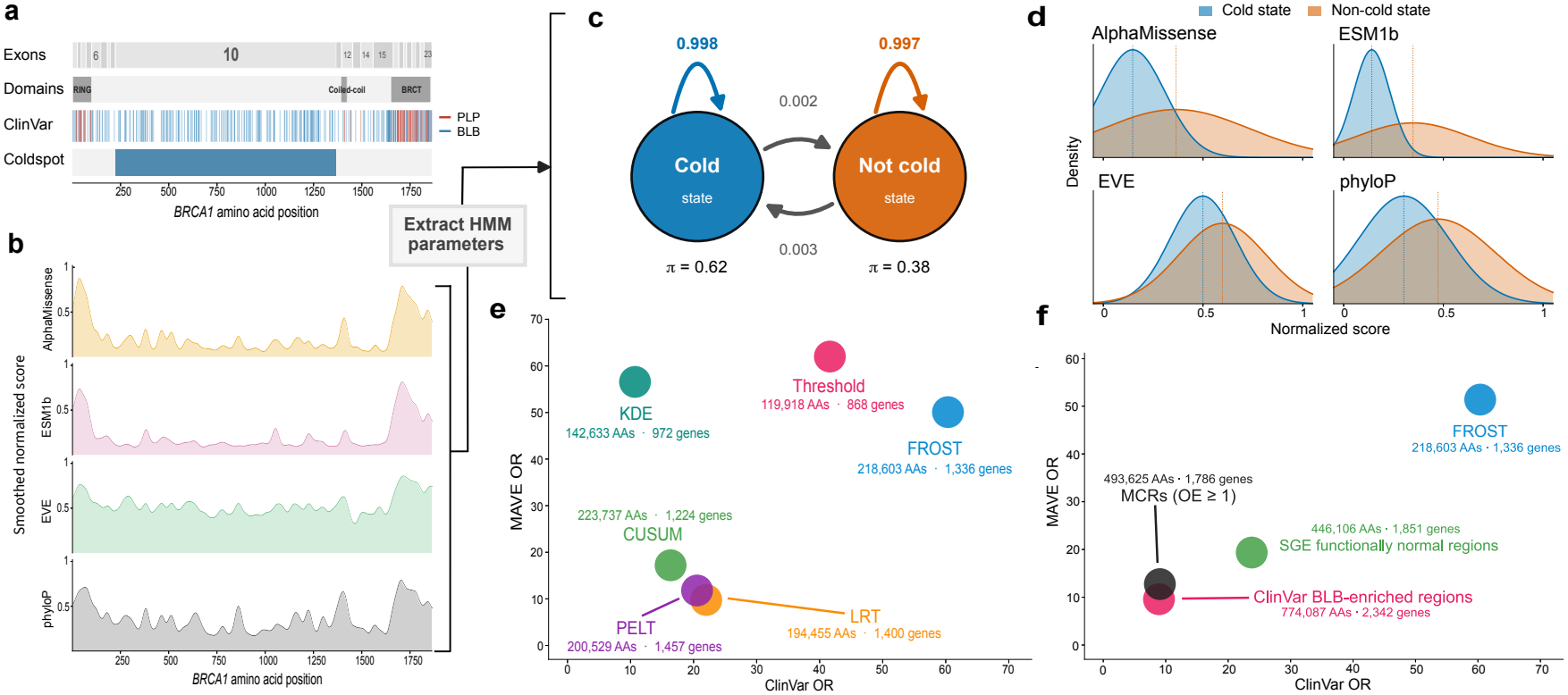
Parameterization of FROST. (a) Gene-level view of *BRCA1* plotted against amino acid position. Tracks show, from top: exon structure; annotated protein domains (RING, coiled-coil, BRCT); ClinVar missense variants classified as pathogenic (PLP, red) or benign (BLB, blue); and the coldspot (blue bar) corresponding to positions 224–1366 (exon 10)^10^. (b) Per-position feature profiles: AlphaMissense, ESM1b, EVE and phyloP. Each score was capped at the 1st and 99th percentiles within *BRCA1* and min–max scaled to [0,1], with ESM1b sign-inverted so that higher values indicate greater predicted deleteriousness or evolutionary constraint for all four features. Profiles are Gaussian-smoothed (σ = 15 residues) for display. (c) Architecture of the two-state multivariate HMM. All parameters were estimated once from *BRCA1* by direct counting under the labelling in (a). Values on arrows denote transition proportions. π denotes each state’s initial probability, set to the proportion of *BRCA1* residues assigned to that state. (d) Marginal emission densities for each feature under the Cold (blue) and Not-Cold (orange) states; features are modelled as conditionally independent given state (diagonal covariance), and dotted vertical lines mark state-specific means. (e) Discrimination and coverage for six segmentation strategies applied to identically preprocessed feature tracks: fixed threshold, CUSUM, PELT, recursive likelihood-ratio test (LRT), kernel density estimation (KDE), and the mvHMM (FROST). Each point is one method, positioned by OR_ClinVar_ (x axis) and OR_MAVE_ (y axis). Labels give the number of amino acids called cold and the number of genes with at least one coldspot. (f) Discrimination and coverage across four training sets used to fit the mvHMM for coldspot detection, applied to identically preprocessed feature tracks: training on the *BRCA1* coldspot as shown in **a** (FROST), ClinVar BLB-enriched regions, SGE regions enriched for normal function, and unconstrained missense constraint regions (MCRs; OE ≥ 1). Each point represents one training approach. Labels give the number of amino acids called cold and the number of genes with at least one coldspot.

We therefore developed FROST, a two-state mvHMM that segments proteins into Cold (mutationally tolerant) and Not-Cold states from four features: three unsupervised VEPs (AlphaMissense, ESM1b and EVE) and low evolutionary constraint (phyloP). Its parameters were estimated once from *BRCA1*, with residues 224–1366 labeled Cold, and held frozen thereafter. Transition probabilities were highly self-persistent (P(Cold→Cold) = 0.9982; P(Not-Cold→Not-Cold) = 0.9971; **Fig. 1c**), favoring contiguous segments over isolated positions. Emission means were lower in the Cold state for all four features, with the clearest separation for ESM1b and the weakest for EVE (**Fig. 1d**), mirroring the score profiles across *BRCA1* exon 10 (**Fig. 1b**). Cold and not-cold states were assigned by Viterbi decoding^18^.

Since FROST does not train on clinical labels, we could evaluate candidate methods by calculating an odds ratio (OR) for enrichment for benign versus pathogenic ClinVar variants (OR_ClinVar_). We also evaluated coldspots by calculating ORs for the enrichment of functionally normal versus abnormal MAVE variants (OR_MAVE_) and considered amino acid and gene coverage. Five of the six methods identified coldspots independently from each feature and defined the final coldspots as the regions shared across all four feature-specific predictions. The mvHMM, which models the four features jointly, gave the best combination of enrichment and coverage (**Fig. 1e**) and outperformed univariate HMMs fitted to each feature (**Extended Data Fig. 1a**). Training on the *BRCA1* coldspot yielded stronger enrichment than training on coldspots defined from ClinVar, MAVE data, and unconstrained MCRs (OR_ClinVar_ = 60.4, 95% CI 51.2-71.2; OR_MAVE_ = 50.1, 95% CI 33.6-74.7; **Fig. 1f**). Gene-specific re-estimation, alternative emission distributions, decoding strategies and segmentation thresholds did not improve performance (**Extended Data Figs. 2–3**).

### FROST coldspots are strongly depleted of pathogenic and functionally abnormal variants

We applied FROST to the 2,748 disease-associated genes from GenCC with at least one pathogenic missense variant, excluding the training gene *BRCA1* (**Fig. 2a**), and collapsed multiple single-nucleotide variants that encode the same amino acid substitution into a single variant (**Methods**). FROST identified 2,729 distinct coldspots of at least 40 amino acids across 1,336 genes (**Fig. 2a**). Overall, 48.6% of target genes contained at least one predicted coldspot. These regions cover 15.2% of all amino acid positions encoded by target genes (217,910/1,434,651), encompassing 1,249,651 possible missense variants (**Fig. 2b**). Thus, FROST identifies a substantial set of protein regions that could be assigned benign coldspot evidence for missense variant classification. Notably, 85,929 ClinVar VUS representing 16.7% of total missense VUS in these genes fall within predicted coldspots, indicating that coldspot membership could provide a scalable source of benign evidence for a substantial number of currently unresolved variants.

**Fig. 2:**
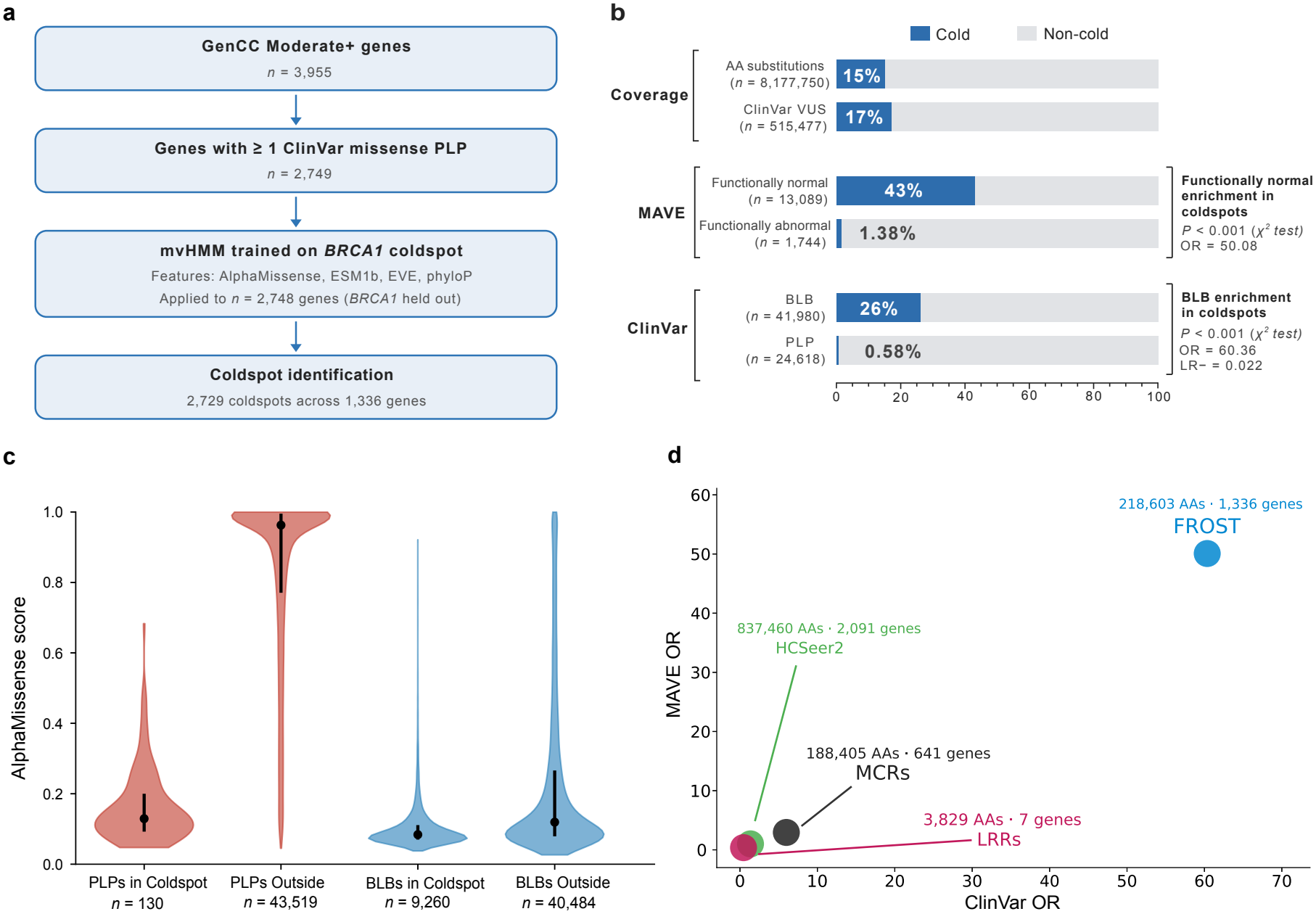
Application and benchmarking of FROST across disease-associated genes. (a) Coldspot identification workflow. Genes were filtered to include the 3,955 disease-associated genes with at least moderate GenCC^42^ gene-disease validity and 2,749 carried at least one ClinVar missense pathogenic (PLP) variant. The two-state FROST was applied to these genes, yielding 2,729 coldspots of ≥40 amino acids across 1,336 genes. (b) Bar plots for the indicated class of variants falling inside (cold; blue) or outside coldspots (not cold; grey). Group sizes are provided at left and percentages are shown within bars. Enrichment of BLB and of functionally normal variants in coldspots was assessed by a two-sided χ² test; odds ratios (OR) and, for ClinVar, the negative likelihood ratio (LR) for coldspot membership are provided. (c) Distribution of maximum AlphaMissense scores at amino acid positions for ClinVar pathogenic (PLP, red) and benign (BLB, blue) missense variants, split by whether the variant falls inside or outside a predicted coldspot, across all genes containing at least one coldspot. Violins show the full distribution; black points indicate the median, and vertical bars indicate the interquartile range (IQR). Group sizes are provided below each violin. (d) Comparison of FROST with previously reported approaches for identifying benign-enriched regions: unconstrained missense constraint regions (gnomAD observed/expected ≥1), low-risk regions (LRRs) and HCSeer2. Each point is one method, positioned by OR_ClinVar_ (x axis) and OR_MAVE_ (y axis); the size of the point is proportional to the total number of genes having at least 1 coldspot.

Clinical and functional benchmarks confirmed robust enrichment for benign and functionally normal variation (**Fig. 2b**). FROST showed strong enrichment for functionally normal variants in MAVE datasets^14,19^; 42.7% of functionally normal variants (5,567/13,033) fell within predicted coldspots, compared with 1.4% of functionally abnormal missense variants (24/1,669), yielding an OR_MAVE_ of 50.1 (95% CI, 33.6-74.7). Coldspots encompass 26.1% of all BLB missense variants (10,973 / 41,980) compared to 0.58% of PLP variants (143 / 24,618), yielding a OR_ClinVar_ of 60.4 (95% CI, 51.2-71.2). To examine the 143 pathogenic variants that fall within coldspots, we determined their VEP score distributions. Detailed examination of score distributions of PLP variants within coldspots are largely consistent with benign variation (**Fig. 2c and Extended Data Fig. 4**). Manual review of ClinVar submission comments for these 143 PLP variants did not identify a predominant pathogenic mechanism that explained their benign VEP scores, suggesting that errors are heterogeneous. Additionally, FROST recovered 93% of the *BRCA2* coldspot positions defined by the ClinGen Variant Curation Expert Panel (VCEP)^11^ (**Extended Data Fig. 5**). Together, these results indicate that FROST robustly identifies regions depleted of pathogenic and functionally abnormal missense variation while capturing a substantial fraction of benign and functionally normal variation, and agrees closely with expert-curated coldspots.

### Benchmarking the performance of FROST against other coldspot identification approaches

We benchmarked the performance of FROST against three previously reported approaches for identifying regions enriched for benign variation: unconstrained missense constraint regions (MCRs)^4^, low-risk regions (LRRs)^13^, and HCSeer2^20^ **(Fig. 2d, Methods)**. FROST substantially outperformed all three approaches against both clinical and functional benchmarks. FROST’s OR_ClinVar_ of 60.4 and OR_MAVE_ of 50.1 were 10 and 17x better, respectively, than unconstrained MCRs (OR_ClinVar_ = 6.0, OR_MAVE_ = 2.9), 131 and 135x better than LRRs (OR_ClinVar_ = 0.46, OR_MAVE_ = 0.37), and 43 and 50x better than HCSeer2 (OR_ClinVar_ = 1.4, OR_MAVE_ = 1.0) even though it used ClinVar labels in its training. A smaller footprint did not explain this advantage relative to MCRs and LRRs: FROST covers 15.2% of residues, compared with 13.1% for MCRs and 0.3% for LRRs. HCSeer2 covers substantially more (58.4%), so its OR is not directly comparable at equal stringency. Furthermore, pairwise odds ratio comparisons between FROST and each competing method—restricted to genes with coldspots called by both approaches—still favored FROST (**Extended Data Fig. 1b**). These results demonstrate that gnomAD-based measures of regional missense constraint, population-based measures of disease risk, and multimodal genomic predictions identify benign-enriched regions less effectively than modeling regional patterns of VEP-predicted substitution tolerance. FROST therefore provides a more discriminative approach for identifying regions enriched for benign and functionally normal variation across disease-associated genes than existing coldspot detection methods.

### Exploring coldspot predictions across genes with FROST

Because the aggregate OR_ClinVar_ and OR_MAVE_ pool variants across many genes, we therefore estimated enrichment separately for each gene (**Supplementary Table 1**). Among the 38 genes with at least 50 PLP and 50 BLB missense variants the OR_ClinVar_ showed substantial heterogeneity, ranging from 1.05 (*KCNT1*) to 207.2 (*NSD1*), with 76% of genes having 95% confidence intervals excluding 1 (**Fig. 3a**). Similarly, all six genes with sufficient MAVE coverage showed strong enrichment of functionally normal variants within coldspots, with OR_MAVE_ ranging from 20.1 (*KCNE1*) to 86.7 (*BARD1*; all *p* < 1 × 10^−7^; **Fig. 3b**). Thus, the depletion of pathogenic and functionally abnormal variation within coldspots is consistent across individual genes rather than concentrated in a few. Per-gene confidence intervals were nevertheless wide, reflecting the small number of PLP variants that fall within coldspots in any single gene, and estimates for less well-annotated genes remain correspondingly uncertain (**Supplementary Table 1**).

**Fig. 3:**
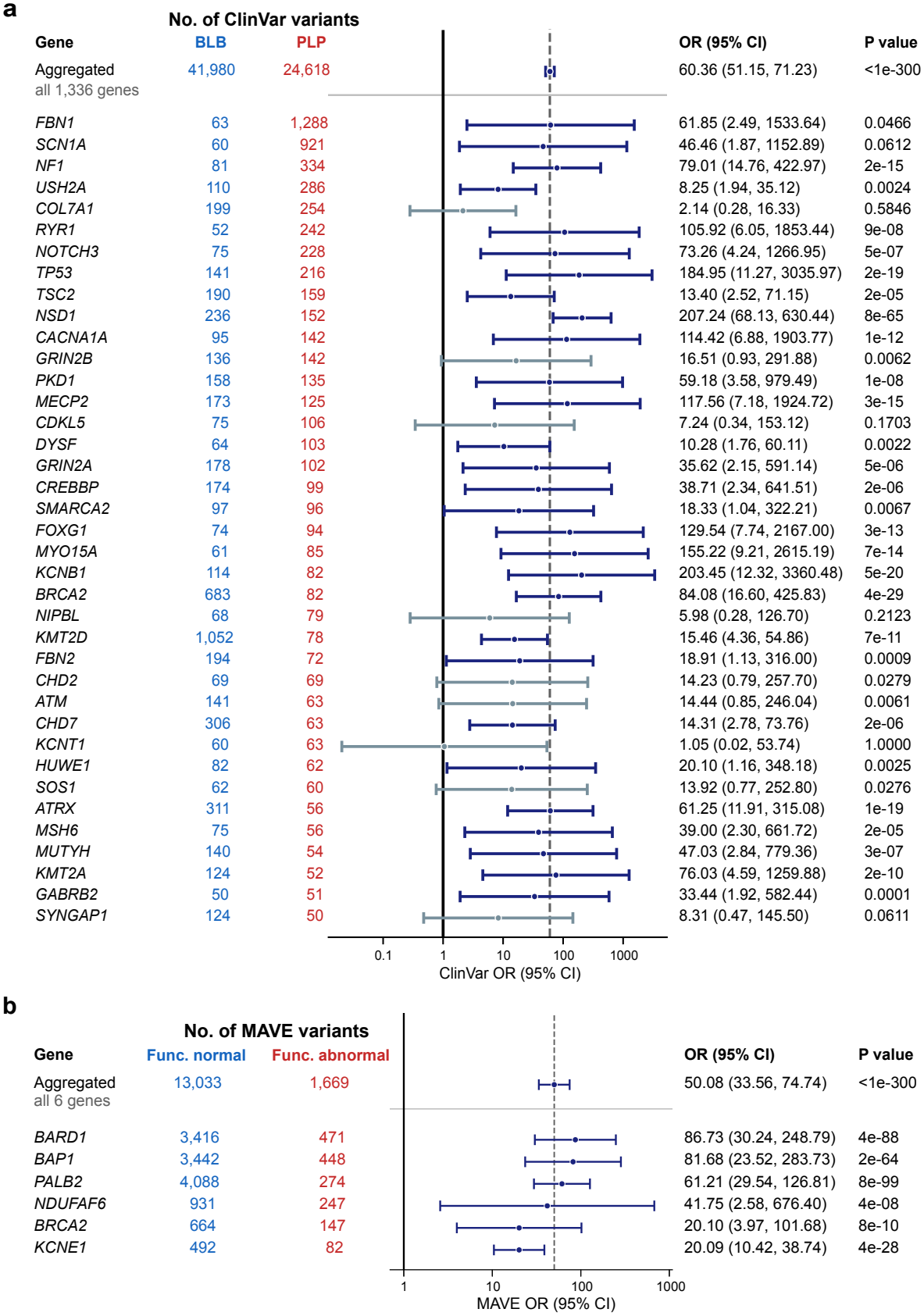
Per-gene odds ratio analysis. Depletion of pathogenic variation within predicted coldspots estimated separately for each gene rather than pooled across genes. ClinVar variants were cross-tabulated by classification (benign or likely benign, BLB; pathogenic or likely pathogenic, PLP) and by coldspot membership, and the odds ratio computed as the odds of a variant inside a coldspot being BLB rather than PLP relative to the same odds outside, such that values above 1 indicate depletion of pathogenic variation within coldspots. Odds ratios carry the Haldane–Anscombe correction, confidence intervals are Woolf intervals, and *P* values are two-sided Fisher’s exact tests on the uncorrected counts. Points and whiskers show the odds ratio and its 95% confidence interval, with the number of variants in each class given at left; the solid vertical line marks the null and the dashed line the aggregated estimate, shown as its own row above each panel. (a) Genes with at least 50 PLP and 50 BLB variants, ranked by number of PLP variants. (b) The 6 genes with sufficient multiplexed assay coverage (≥10 distinct functionally classified

To examine how these coldspots appear at the level of an individual protein, we next examined *BAP1*, one of the six targets with MAVE coverage, in which coldspots were strongly enriched for both functionally normal (OR_MAVE_ = 81.7; **Fig. 3b**) and benign ClinVar variants (OR_ClinVar_ = 55.0; **Supplementary Table 1**). *BAP1* encodes a tumor suppressor deubiquitinase involved in chromatin regulation and transcriptional control, and pathogenic variants are associated with *BAP1*-related tumor predisposition syndrome, which confers increased risk of several malignant and benign tumors. The protein contains an N-terminal ubiquitin C-terminal hydrolase (UCH) catalytic domain and a C-terminal ubiquitin-like (ULD) domain that contributes to interactions with partner proteins^21^. FROST identified three coldspots (amino acids 272–353, 385–442, and 571–624), each marked by contiguous runs of low normalized scores across all four input features (**Fig. 4**). All three lie outside the annotated UCH and ULD domains and the two missense-constrained regions^4^. Importantly, the coldspots do not simply correspond to regions outside annotated domains: intervening and flanking segments, including amino acid positions ∼450–550, retain relatively high feature scores and are not detected as coldspots. Thus, FROST resolves localized regions of predicted mutational tolerance across BAP1 rather than simply partitioning the protein according to domain boundaries.

**Fig. 4:**
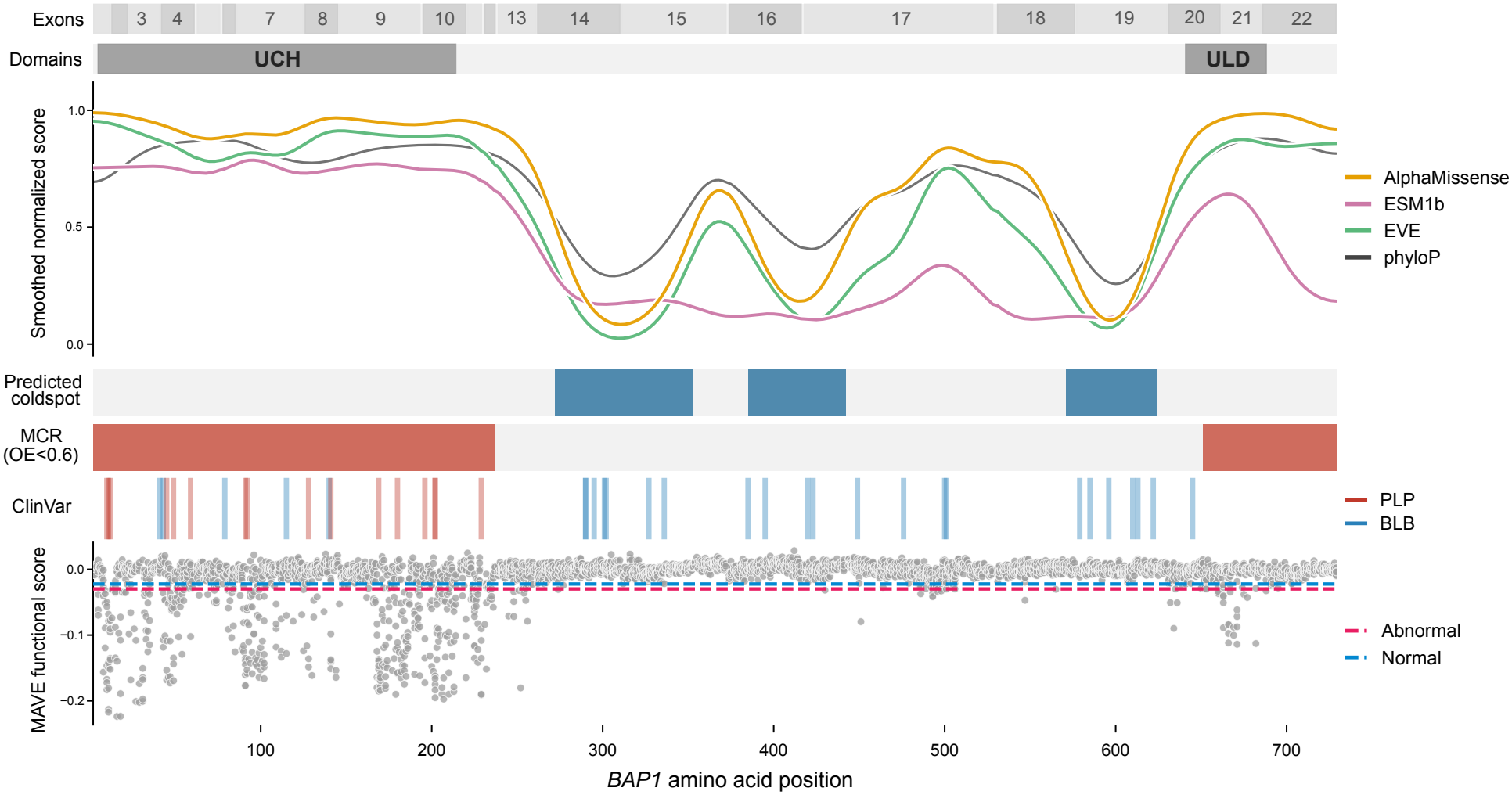
Application of FROST to BAP1 identifies internal coldspots supported by orthogonal functional, clinical and population data. Gene-level view of *BAP1* plotted against amino acid position, with all tracks sharing a common x-axis. From top: exon structure; annotated protein domains (UCH catalytic domain, ULD); normalized per-position scores for AlphaMissense, ESM1b, EVE and phyloP, where higher values indicate greater predicted deleteriousness or evolutionary constraint; ClinVar missense variants classified as pathogenic/likely pathogenic (red, n = 16) or benign/likely benign (blue, n = 27); per-variant functional scores from a saturation genome editing assay^22^, where more negative values indicate greater measured loss of function, with dashed lines marking calibrated thresholds for functionally abnormal (red) and functionally normal (blue)^19^; missense-constrained regions (constrained MCR; observed/ expected < 0.6)^4^; and coldspots predicted by FROST (blue bars; AAs 272–353, 385–442 and 571– 624) using the frozen parameters in Fig. 1.

All 16 PLP missense variants in *BAP1* lie outside predicted coldspots and are concentrated within the UCH domain, whereas 17/27 BLB variants fall within the coldspots. Consistent with these clinical annotations, measurements from a MAVE using saturation genome editing to measure cellular fitness^22^ showed a marked enrichment of functionally normal variants within predicted coldspots^19^. Of the 1,088 assayed missense variants located within coldspots, 1,080 were functionally normal and only 2 were loss-of-function. Across the entire gene, coldspots contained 31% (1080/3442) of all functionally normal amino acid substitutions but only 0.4% (2/448) of all loss-of-function substitutions. Together, these clinical and functional data support the interpretation of the predicted coldspots as regions of increased tolerance to missense variation in *BAP1*.

### Coldspots reveal distinct patterns of mutational tolerance

To further evaluate coldspots, we examined their distribution relative to missense constraint in population and tumor sequencing databases and assessed how protein structure and alternative exon usage across transcripts affected coldspot assignment.

We first asked whether MCRs^4^ were depleted from coldspots (OE < 0.6, **Methods**). Amino acid positions within coldspots showed a strong depletion of overlap with MCRs, with only 1.6% of coldspot positions overlapping constrained regions compared with 18.7% expected under a permutation test (n = 1,000; *p* < 0.001; **Fig. 5a**). Although coldspots are strongly depleted of MCRs, this depletion alone does not explain their enrichment for benign variation: missense tolerance annotations derived from the same framework^4^ does not reliably identify regions with the same degree of benign or functionally normal enrichment as FROST (**Fig. 2d**). This suggests that the mutational tolerance captured by coldspots extends beyond population-level missense constraint, incorporating complementary evolutionary, sequence and protein structure signals captured by AlphaMissense, EVE, ESM1b, and phyloP.

**Fig. 5:**
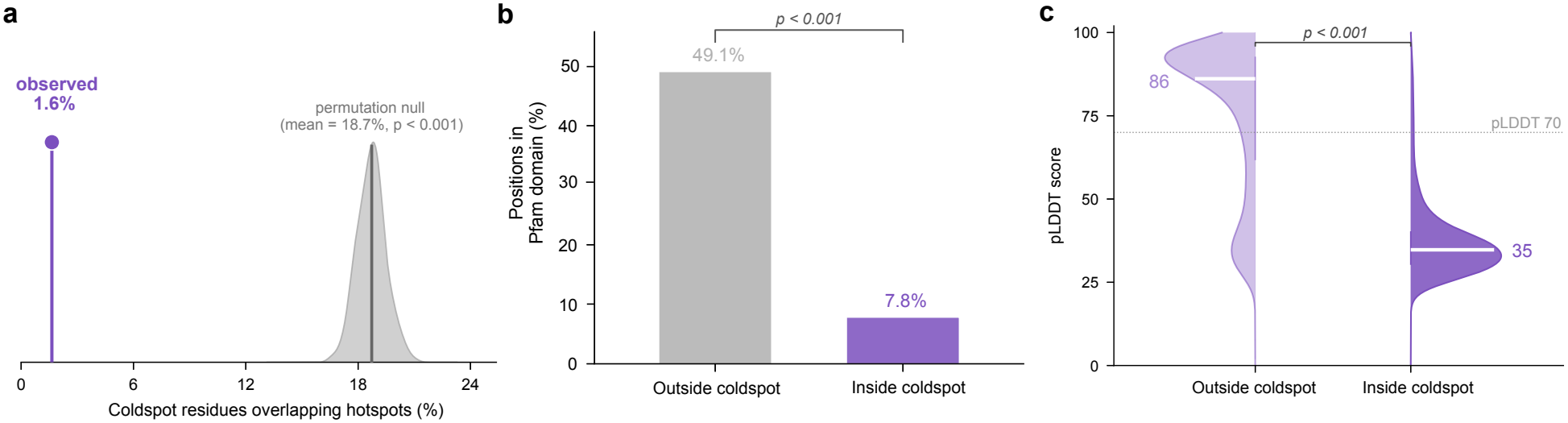
The relationship between coldspots and population frequency and protein structure features. (a) Permutation test comparing the observed overlap between coldspot positions and missense constrained positions (OE<0.6)^4^ (purple, 1.6%) with a null distribution generated by randomly relocating each coldspot segment within its corresponding gene. The number and length of coldspot segments were held fixed, as were gene boundaries, across 1,000 permutations. The grey density shows the resulting null distribution (mean, 18.7%), with the white dashed line indicating the null median. The empirical *P* value is the proportion of permutations with overlap at least as extreme as the observed overlap. (b) Percentage of amino acid positions falling within an annotated Pfam domain^27^, shown for positions outside versus inside coldspots. *P* value from Fisher’s exact test. (c) Distribution of per-position AlphaFold pLDDT scores outside (light purple) versus inside (dark purple) coldspots. Half-violins show the full distribution; white horizontal lines and adjacent numerals indicate the median pLDDT scores (86 and 35). The dotted line marks pLDDT 70, a commonly used threshold below which predictions are considered low confidence. *P* value from a two-sided Mann–Whitney *U* test.

Although VEPs perform well for predicting loss-of-function variants, they are less effective for gain-of-function variants^23^. We therefore asked whether functionally important variants that VEPs may miss, such as gain-of-function variants, could be spuriously enriched in coldspots. Recurrently mutated cancer hotspot residues^24–26^ are subject to positive selection in tumors and include gain-of-function variants in oncogenes, although some hotspots in tumor suppressors reflect loss of function. We used these residues as an imperfect proxy for gain-of-function variation and found that these residues were identified at ¼ of the expected rate (*p* = 0.001) and thus not enriched in coldspots (**Extended Data Fig. 6**).

Next we asked if structured domains were depleted from coldspots. We used Pfam annotations^27^ to define domain regions and classified amino acid positions lacking a Pfam domain annotation as non-domain regions. Only 7.8% of coldspot amino acid positions fell within domains, compared to 49.1% of positions outside coldspots (*p* < 0.001, Fisher’s exact test; **Fig. 5b**). Because coldspots were depleted from structured domains we asked if coldspots were enriched for disordered regions. Using AlphaFold per-residue confidence scores (pLDDT<70, for structural disorder)^28^, the median pLDDT within coldspots was 35, compared to 86 outside coldspots (*p* < 0.001; two-sided Mann–Whitney U test; **Fig. 5c**). Because structured domains were depleted and disordered regions were enriched, we asked if coldspots could be identified by disorder alone. While disorder as estimated by pLDDT <50 can enrich for benign and functionally normal variants, FROST shows markedly better ClinVar performance (OR_ClinVar_ 60.4 vs 9.92; **Extended Data Fig. 1a**).

We also investigated whether coldspots were preferentially spliced out in alternative transcripts, which could provide an additional explanation for their apparent mutational tolerance. Although this pattern was observed for exon 10 of *BRCA1*^29,30^ (**Extended Data Fig. 7a**), it was uncommon across the broader set of coldspot regions (**Extended Data Fig. 7b**). Thus, exon exclusion from transcripts does not appear to be a general explanation for coldspot assignment.

Together, these analyses indicate that coldspots are depleted from regions with high population-level missense constraint and annotated protein domains and increased structural disorder, but cannot be explained by any of these properties alone. Rather, the ability of FROST to identify highly tolerant regions appears to arise from the integration of complementary sequence, evolutionary and structural signals captured by its constituent VEP features.

### Assessing coldspots within the ACMG/AMP variant classification framework

Many of the variants within coldspots have VEP scores that point toward benignity (**Fig. 1b**, **2c**) and indeed, many are already assigned benign VEP evidence by quantitative calibration methods^31–33^. Therefore, what is the added value of coldspot evidence?

We first asked how much evidence could be assigned to variants within coldspots to quantify their potential value for clinical variant classification. Across all genes containing at least one coldspot, 26.14% of BLB variants fell within coldspots, compared with 0.58% of PLP variants, corresponding to a LR^−^ of 0.022 which corresponds to strong benign evidence (−4 points) under the Bayesian adaptation of the ACMG/AMP evidence framework **(Fig. 2b)**^34^. This means that the 85,929 variants that are currently VUS or 1,249,651 possible missense variants that could become VUS if identified in the clinic could receive strong benign evidence or −4 points.

Next, we asked whether variants in coldspots had already been assigned benign VEP evidence under the current genome-wide VEP calibration and, if so, at what strength **(Fig. 6a)**. No variants had strong benign VEP evidence (−4 points) under the genome-wide calibration^31^. Most variants had weaker benign evidence (−3 to −1 points), comprising 85% of variants, while the remaining 15% (186,991/1,249,651) had no benign VEP evidence (0 points). Thus, coldspots could provide strong benign evidence for many variants that currently receive only weak or no benign evidence from the current ClinGen recommended VEP calibration. The same trend was observed using more advanced gene-specific and domain-based calibration approaches^33^ **(Extended Data Fig. 8)**.

**Fig. 6:**
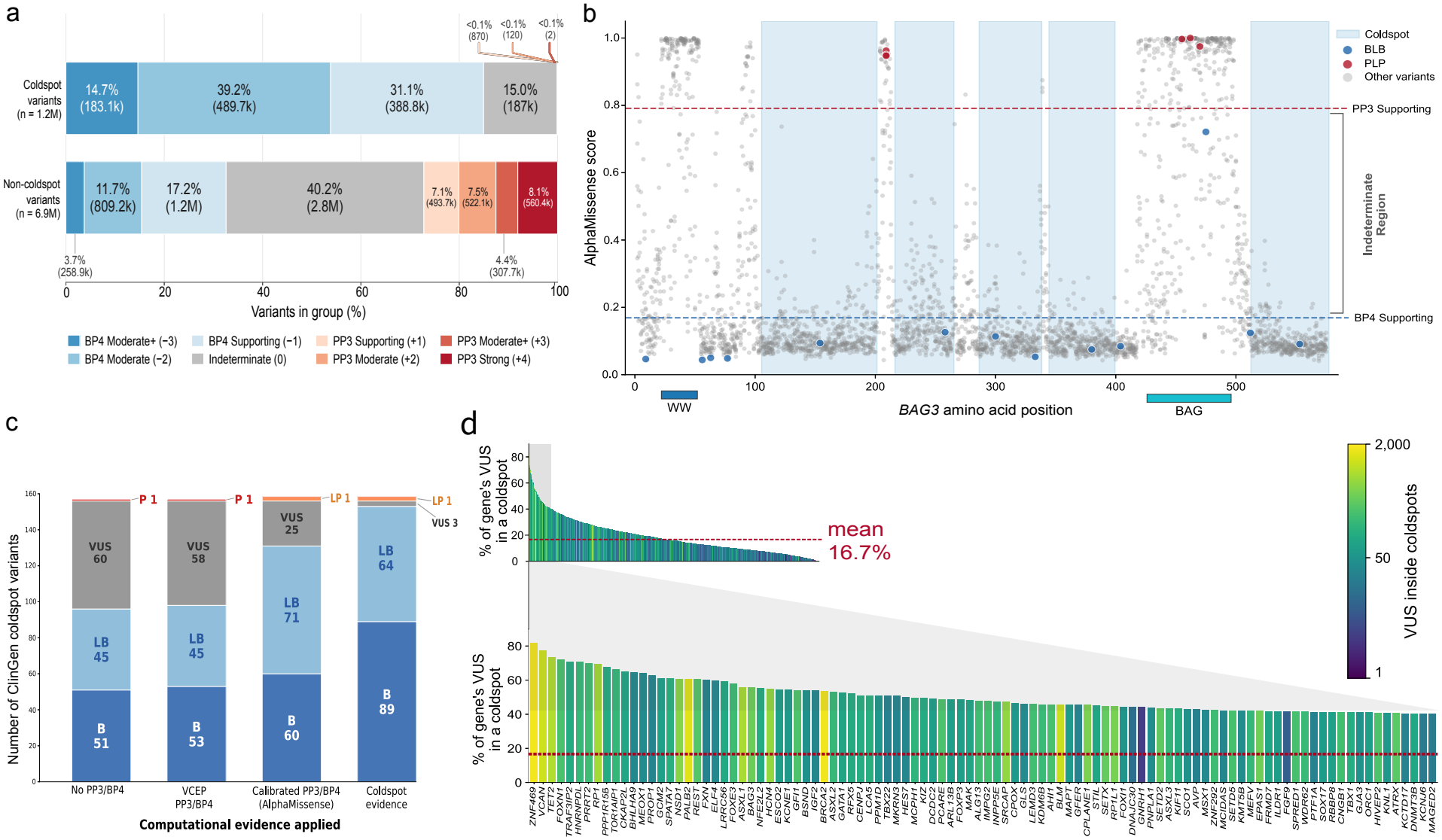
Coldspot membership provides strong benign evidence not captured by computational calibrations. (a) Distribution of AlphaMissense evidence strengths assigned under genome-wide calibration^31,32^ across 1,336 genes, comparing all possible missense variants in coldspot regions with those in the rest of the gene. Categories run from moderate+ benign (BP4 Moderate+) through indeterminate to strong pathogenic (PP3 Strong); bars show the percentage of variants in each group, with absolute counts in parentheses. (b) AlphaMissense score landscape for *BAG3* plotted against amino acid position. Grey points show all possible missense variants; ClinVar PLP (red) and BLB (blue) variants are overlaid. Shaded bands mark predicted coldspots; annotated WW and BAG domains are shown below the axis. Dashed lines mark the pathogenic-supporting (PP3) and benign-supporting (BP4) thresholds^31^, with the intervening indeterminate interval bracketed at right. (c) Reclassification of 157 ClinGen VCEP-curated missense variants, across 34 genes, that fall within predicted coldspots. Each bar recalculates the ACMG/AMP classification from the same VCEP evidence set, varying only the VEP (PP3/BP4) evidence applied. Left: VEP evidence removed. Second: PP3/BP4 as applied by the VCEP, reproducing the original classification. Third: VCEP PP3/ BP4 removed and replaced with calibrated AlphaMissense evidence (Bergquist et al.)^31^. Right: VCEP PP3/BP4 removed and replaced with strong benign evidence (−4 points) from coldspot membership. Stacked bars show the number of variants in each ACMG/AMP class. (d) The top plot shows the percentage of each gene’s ClinVar VUS that fall within predicted coldspots; bar colour indicates the number of VUS within coldspots and the dashed line the aggregated percentage across all VUS in the 1,336 genes with at least 1 coldspot. The bottom plot shows the 100 highest-ranking genes, labelled.

Importantly, the vast majority of missense variants that were calibrated to have pathogenic evidence are not found in coldspots (99.9% for AlphaMissense) **(Fig. 6a)**. The 992 missense variants receiving pathogenic evidence represent isolated high-scoring AlphaMissense outliers within otherwise low-scoring coldspot regions. Of these, only 8 have a definitive ClinVar variant mapped to the position, all of which are classified as BLB. Sensitivity analyses using alternative VEPs, newer calibration frameworks including gene-specific calibrations, and domain-based calibration likewise showed that coldspot positions rarely receive pathogenic evidence **(Extended Data Fig. 8)**^33^. Thus, coldspot positions are highly depleted of variants that are assigned pathogenic evidence by current calibrations^31–33^.

*BAG3* provides an example in which coldspot membership resolves variants that remain indeterminate under currently ClinGen-accepted VEP calibration **(Fig. 6b)**^32^. *BAG3* encodes a multidomain co-chaperone involved in protein quality control and maintenance of muscle cell function; pathogenic variants are associated with dilated cardiomyopathy and myofibrillar myopathy. BAG3 contains an N-terminal WW domain and a C-terminal BAG domain, which mediate interactions with proline-rich proteins and HSP70/HSC70, respectively^35^. Predicted coldspots flank both annotated domains. None of the 7 PLP variants fall within a predicted coldspot, whereas 5 of 14 BLB variants do. Consistent with the enrichment of benign variation in these regions, AlphaMissense scores for coldspot missense variants are shifted toward the benign end of the range. However, standard AlphaMissense calibration assigns benign-supporting or stronger evidence to only 1,627 of 1,866 (87%) coldspot missense variants, leaving 239 (13%) in the interval between the benign-supporting and pathogenic-supporting thresholds, where no evidence is assigned in either direction. Two of the five BLB variants within *BAG3* coldspots fall within this indeterminate interval and therefore receive no benign VEP evidence under standard VEP calibration. More broadly, 358 of 639 *BAG3* VUS (56%) fall within predicted coldspots, including 35 (10%) that receive 0 points from VEP calibration. Thus, despite their location within regions of predicted mutational tolerance, these variants remain unresolved by standard VEP evidence; alternatively coldspot membership could provide strong benign evidence.

To illustrate the impact of coldspot evidence in clinical variant classification we examined variants from the ClinGen Evidence Repository^36^ that fell within coldspots. Variant Curation Expert Panels submit variant classifications to the repository along with all of the evidence used for the classifications. Because all the evidence used to classify the variants is known, existing VEP evidence can be removed and variant classifications can be recomputed to reduce circularity when evaluating the performance of coldspot evidence. There were 157 variants across 34 genes that fell within coldspots **(Supplementary Table 2).** Of these, 86 variants (55%) had BP4 evidence applied, 3/157 (1.9%) had PP3 evidence applied, and 68/157 (43%) had no VEP evidence applied. After removing the VEP evidence and recalculating the classifications there were 96 BLB variants, 60 VUS (38%), and 1 PLP variant (0.6%). Applying VCEP-applied VEP evidence only reduced the VUS count from 60 to 58, a 3% reduction. Applying VEP evidence from current ClinGen-accepted calibration^31^ reduced the VUS count from 60 to 25, a 58% reduction. In contrast, applying strong benign evidence from coldspot evidence instead of VEP evidence reduced the VUS count from 60 to 3, representing a 95% reduction in VUS, while the single PLP variant remained classified as PLP (**Fig. 6c**).

Coldspot evidence resolved VUS that calibrated AlphaMissense evidence could not in two ways. First, it supplied benign evidence for variants that received no VEP evidence (5 of the 25 remaining VUS). Second, it outweighed pathogenic criteria that weaker VEP evidence could not offset: 23 of the 25 remaining VUS carried pathogenic criteria, and coldspot evidence resolved 20 of them. All except three of these 23 had PM2 applied, which indicates that a variant is absent or rare in population databases^9^. ACMG is phasing out PM2 as a pathogenic criterion, and it is expected to be removed in the next version of the variant classification guidelines^37^. Of the three variants without PM2, two carried only PP2, a gene-level criterion for genes with few benign missense variants, and both became Likely Benign. The third carried variant-specific clinical evidence of moderate strength (ClinVar accession VCV000972814.12) and remained a VUS even after applying coldspot evidence. Thus, the pathogenic evidence that coldspot evidence outweighed was mostly rarity (PM2) and gene-level criteria (PP2); it did not override stronger variant-specific clinical evidence. Coldspot evidence also upgraded 29 variants from Likely Benign to Benign, including 10 with pathogenic criteria, 7 of which had PM2 applied. Coldspot evidence therefore both resolves VUS and strengthens existing benign classifications.

We next assessed the per-gene effect of coldspot evidence. Although coldspots contained 17% of VUS overall in genes with predicted coldspots, this share varied substantially across genes, exceeding 50% or more in 42 genes, including ACMG secondary findings genes *BAG3* and *PALB2* (**Fig. 6d**). These represent the subset in which a single line of regional benign evidence would resolve the largest share of a gene’s VUS burden. We also asked, for each gene, what proportion of its coldspot missense variants are assigned no evidence under current ClinGen-accepted calibration^31^. We report this distribution across all 1,336 genes **(Extended Data Fig. 9a)** and for the 100 genes with the highest proportion, including *MYBPC3*, *TTN*, and *APOB* **(Extended Data Fig. 9b)**.

Coldspot evidence would be most valuable for genes that lack other sources of evidence and that are frequently tested in the clinic. Only 12.8% of genes with at least one coldspot (171 genes) have MAVE data on MaveDB^38^. Coldspots also affect genes of significant clinical relevance. 47% of the 250 most frequently tested genes in the Genetic Testing Registry^39^ and 50% of the 84 genes on the ACMG secondary findings v3.3 list^40^ contain at least one coldspot. Together, these results show that genes lacking readily accessible MAVE data carry a substantial burden of coldspot VUS, including genes that are widely tested in the clinic (**Fig. 7a, Supplementary Table 3**). To facilitate exploration of these predictions, all 1,336 genes with predicted coldspots are available on PredictMD, illustrated here for *BLM*, a clinically tested gene without MAVE data available on MaveDB (**Fig. 7b**).

**Fig. 7:**
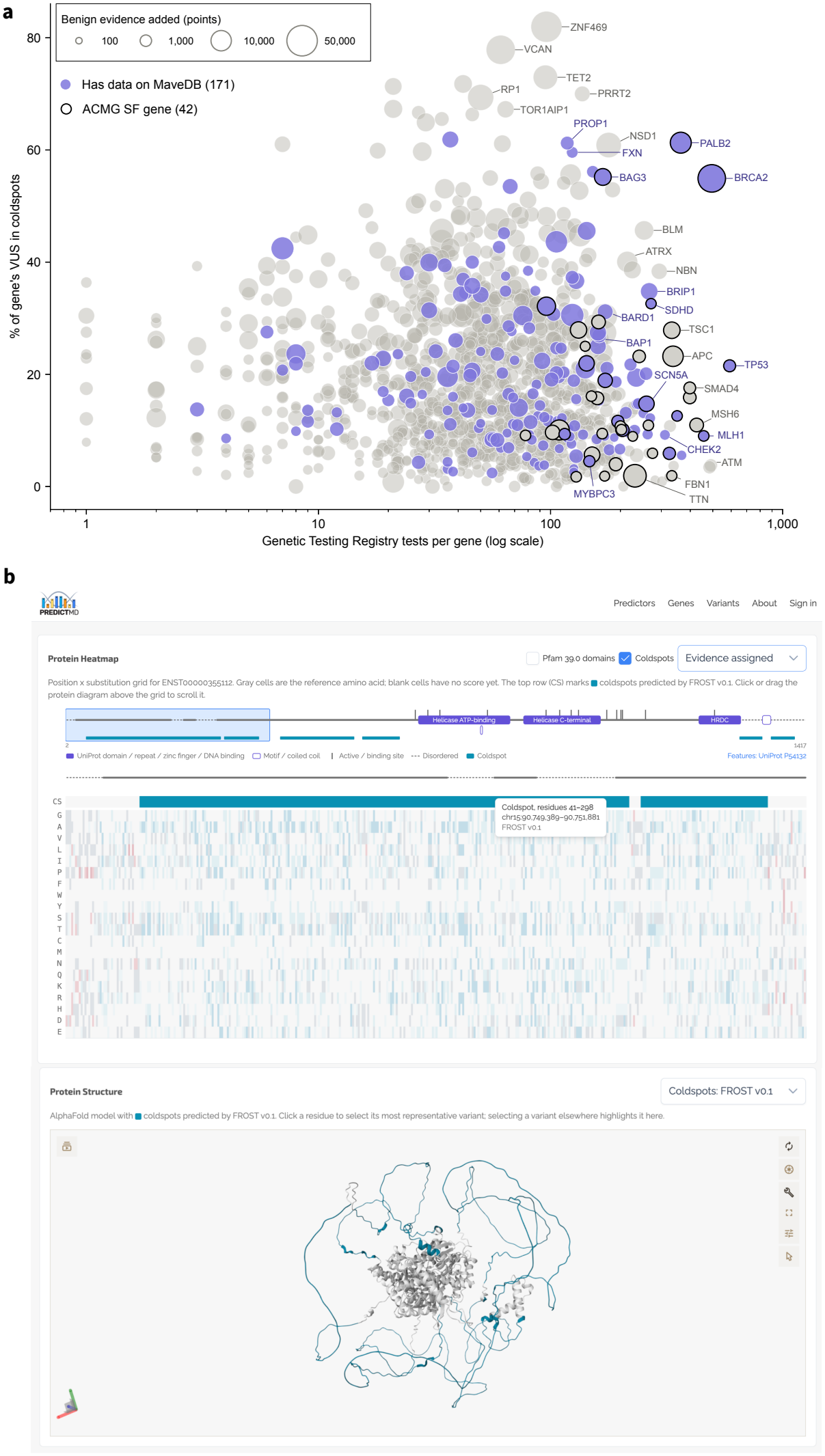
Coldspots are enriched in clinically tested genes lacking MAVE data and can be explored interactively via PredictMD. (a) Gene-level comparison of the fraction of VUS in coldspots and clinical testing volume among 1,333 genes with at least one coldspot and at least one clinical test listed in the NCBI Genetic Testing Registry (GTR)^39^ (three genes with no GTR tests are not shown). Each bubble represents one gene. The x-axis shows the number of tests listing the gene in the GTR (log scale), and the y-axis shows the percentage of the gene’s ClinVar variants of uncertain significance (VUS) that fall within coldspots. Bubble area represents the total benign evidence that coldspot membership would add, calculated as 4 points of strong benign evidence for each VUS within a coldspot (reference sizes shown at top left). Genes are colored according to whether MAVE data are available in MaveDB^38^ (purple, n = 171). Black circles indicate ACMG secondary findings genes^40^ containing at least one coldspot (n = 42). (b) PredictMD visualization of FROST-predicted coldspots in *BLM*. (Top) Protein heatmap showing substitution-level evidence across amino acid positions, with FROST-predicted coldspots indicated by horizontal blue bars. Hovering over a coldspot displays its protein and genomic coordinates. Protein domains are annotated above the heatmap. (Bottom) AlphaFold-predicted 3D structure of BLM, with coldspot residues highlighted in blue.

## Discussion

Here we show that a two-state mvHMM trained once on the *BRCA1* coldspot, one of only two genes in which coldspots have been adopted into clinical practice^11^, detects the same signal across 1,336 disease-associated genes. The resulting coldspots are strongly enriched for benign ClinVar variants and functionally normal MAVE variants and provide strong benign evidence (LR^−^ = 0.022)^34^. The model is simple and interpretable and makes no assumptions about biobank composition or population structure. Because it is trained independently of ClinVar outside *BRCA1*, ClinVar remains available as an independent benchmark. Despite not explicitly relying on external labels or population case distributions, FROST achieves strong enrichment for benign variation (OR_ClinVar_ = 60.4; OR_MAVE_ = 50.1), supporting its applicability across a broader set of disease-associated genes.

Variant effect predictors have largely been used to score substitutions one at a time. Our results show that the pattern of predicted effects along a protein carries information that single-variant scores do not. When neighboring residues share a consistently tolerant profile across language-model, evolutionary and conservation signals, the region as a whole behaves as a unit of tolerance, much as mutational hotspots behave as units of pathogenic sensitivity. Coldspots are depleted of regions under population missense constraint (1.6% overlap versus 18.7% expected), of Pfam-annotated domains (7.8% of coldspot positions versus 49.1% outside coldspots) and of recurrent cancer hotspot residues, and they are enriched for predicted disorder. Yet none of these properties alone recapitulates them. Unconstrained MCRs and disorder alone showed much weaker enrichment for benign and functionally normal variation, and exclusion from alternative transcripts, although relevant to *BRCA1* exon 10, did not explain coldspots in general. Coldspots therefore appear to capture a component of protein evolution and constraint that is not visible to population-based constraint metrics, domain annotations or transcript structure. *BAP1* illustrates the point: its coldspots lie outside the annotated domains and constrained regions, yet other non-domain segments (around residues ∼450–550) retain high feature scores and are not called, so coldspots resolve localized tolerance rather than simply partitioning proteins by domain boundaries.

Adopting coldspot evidence in clinical practice would require clinicians to set aside PP3/BP4 for missense variants within coldspots, a substantive change to current practice. We argue that this change should be considered. First, coldspot evidence is at least as reliable as the VEP evidence it replaces: its LR^−^ of 0.022 meets the threshold for strong benign evidence. Second, it changes outcomes. For the 15% of coldspot variants that receive no VEP evidence under current calibration (**Fig. 6a**), coldspot membership provides benign evidence where none exists. For the remaining 85%, which receive weaker benign evidence (−1 to −3), FROST makes classifications more durable: a −4 classification can withstand questionable pathogenic evidence (PM2) that would otherwise reduce a −1 classification to VUS. Among VCEP-curated variants within coldspots, coldspot evidence resolved 95% of VUS compared with 58% for calibrated VEP evidence, without downgrading the single PLP variant to VUS (**Fig. 6c**). Third, it is simple to apply: coldspot membership is a precomputed, binary regional annotation that requires no score interpretation, analogous to regional pathogenic evidence for mutational hotspots (PM1) and to the coldspot criterion already used by the *BRCA1/2* VCEP. Because FROST incorporates VEP scores, coldspot evidence should replace rather than supplement PP3/BP4 to avoid double counting. We therefore recommend that VCEPs and clinical laboratories consider applying strong benign evidence (−4) in place of PP3/BP4 for missense variants within coldspots of genes with a loss-of-function disease mechanism, and that ClinGen evaluate a regional benign criterion to formalize this practice.

The main limitation of our validation is that clinical and functional data remain too sparse to establish performance for most individual genes. Only 8 of the 1,336 genes have as many classified missense variants as *BRCA1*. Per-gene estimates in the best-annotated genes agree with the aggregate, but their confidence intervals are wide (**Fig. 3a**), and only 6 of the 12 genes with sufficient MAVE data have predicted coldspots (**Fig. 3b**). Establishing whether enrichment holds uniformly across genes with different domain architectures and disease mechanisms will require continued growth of ClinVar and MAVE data.

Variant effect predictors now describe the human proteome at single-residue resolution, and the regional patterns within those predictions remain largely unexploited. Coldspots exemplify this regional information: contiguous segments in which several independent predictors agree on tolerance to substitution. Applied as strong benign evidence, coldspot membership could resolve 11% of all ClinVar VUS using a single, precomputed regional annotation, a scale of reclassification that is difficult to achieve through gene-by-gene functional or clinical studies, which typically require substantial resources to resolve the variants of one or a few genes. Because coldspot variants are overwhelmingly functionally normal, coldspots can also help conserve experimental resources: mutational scanning efforts could deprioritize these regions, which span 15% of residues in the genes studied, and focus on the remaining 85%, where functionally abnormal variants are most likely to be found. By converting regional tolerance into a quantitative and reproducible annotation, coldspot detection offers both a lens on protein evolution and constraint and a scalable path toward reducing the global burden of VUS.

## Methods

### ClinVar data

Labeled missense variants were extracted from the August 2026 release (version 2026.08) of ClinVar via the primary tab-delimited file hosted on the NCBI FTP repository^16^. The dataset was filtered to retain single-nucleotide variants with at least one-star review status. This indicates that submitters provided assertion criteria for their classifications. Variants were retained if their clinical significance in the variant summary file was Pathogenic (P), Likely Pathogenic (LP), or Pathogenic/Likely Pathogenic (P/LP), collectively referred to as PLP; Benign (B), Likely Benign (LB), or Benign/Likely Benign (B/LB), collectively referred to as BLB; or Uncertain Significance (VUS). ClinVar variants were mapped to feature scores using matching chromosome, genomic position, reference amino acid, and alternate amino acid.

Variants were collapsed to unique amino acid substitutions within each gene to avoid multiple counting of distinct nucleotide changes encoding the same protein substitution. Where multiple nucleotide-level variants mapped to the same amino acid substitution, a single annotation was retained according to the following priority: PLP, BLB, and VUS. Thus, each unique amino acid substitution contributed at most one labeled missense variant to downstream analyses.

### MAVE data

Published MAVE data were obtained from a curated compilation by Tejura et al. (2026)^14^, with assays representing genes with extensive prior study and established clinical relevance. In the source dataset, raw experimental scores had been converted into ACMG/AMP evidence strengths using ExCALIBR, a quantitative calibration framework^19^.

MAVE data was filtered in the following ways:

1. **Variant and assay quality filtering:** Variants with SpliceAI scores ≥0.2 were excluded^41^. Each assay was required to contain at least one variant with an assigned evidence strength of ≥+4 points and at least one with a strength of ≤−4 points.
2. **Within-assay positional aggregation:** For a given assay at a specific position, the most functionally abnormal call (highest ExCALIBR evidence strength) was retained. If the maximum ExCALIBR points at a position was 0, the score with the maximum absolute magnitude was selected.
3. **Cross-assay integration & conflict resolution:** For the same positions evaluated across multiple assays, the ExCALIBR strength with the highest absolute magnitude was retained. Positions exhibiting conflicting directional evidence strengths across datasets (i.e., simultaneous positive and negative ExCALIBR points) were excluded from downstream analysis.
4. **Transcript mapping:** MAVE variants were merged with the harmonized feature dataset using chromosome, genomic position, reference amino acid, and alternate amino acid as matching keys. Variants without a corresponding match were excluded.

After filtering, 15 MAVE datasets spanning 12 genes and 25,487 unique missense variants remained for benchmarking the mvHMM and comparator methods **(Supplementary Table 4)**.

For MAVE-based evaluation, genes without predicted coldspots were excluded. Genes were also excluded if their combined assays provided non-zero ExCALIBR calls for fewer than 10 unique amino acid positions within their predicted coldspots, summed across all coldspots in the gene.

For all analyses involving MAVE data, variants with an ExCALIBR strength >0 were considered functionally abnormal (loss-of-function), variants with calibrated strengths <0 were considered functionally normal, and variants with scores equal to 0 were considered indeterminate.

### Feature sources

The model utilizes four per-position features derived from published precomputed score sets: AlphaMissense (used as the canonical transcript reference), EVE, ESM1b, and phyloP ^1–3,17^.

### Gene selection and filtering

The initial gene set was restricted to GenCC entries with clinical validity of moderate or greater (n = 3,955) ^42^. The four score sets were merged by matching to the AlphaMissense canonical transcript set. Then variants with a global minor allele frequency of at least 0.01 (from gnomAD v4.1) or a SpliceAI score of at least 0.2 were filtered out ^41,43^. Then on a gene-level, genes that did not contain a ClinVar PLP missense variant were removed, establishing missense variation as a disease-relevant mechanism for each gene. The resulting set of 2,749 genes was used for mvHMM application and all model comparisons and is referred to throughout this study as the *disease-associated gene set*. For each feature, the most deleterious value observed across all possible missense substitutions at a given amino-acid position was retained, yielding one value per amino-acid position per feature. ESM1b scores were sign-inverted so that higher values indicate greater predicted deleteriousness for all four features. Each feature was independently min–max normalized to the interval [0,1] within each gene after clipping values to the 1st and 99th percentiles.

### Genes lacking EVE scores

Because EVE requires deep multiple sequence alignments, scores are unavailable for some proteins^2^. 423 genes contained at least one amino-acid position without an EVE score. For these genes, coldspot detection was performed using the remaining three feature tracks, without imputing missing EVE values.

### Protein disorder analysis

Domain annotations from the Pfam database were used for downstream structural characterization of coldspots^27^. Overlapping domains covering at least 50% of one another were merged; otherwise, the overlapping interval was divided at its midpoint to ensure each amino-acid position received a single domain assignment. To evaluate local structural disorder, per-residue pLDDT confidence scores were extracted from predicted structures in the AlphaFold Protein Structure Database^44^.

### Evaluation of additional variant effect predictors

Precomputed scores for MutPred2 and REVEL were mapped to the AlphaMissense canonical transcript set ^1,45–47^. Transcripts that could not be mapped to the canonical AlphaMissense set were excluded from supplementary evaluations.

### VEP and MAVE evidence calibration

VEP scores were converted to discrete ACMG/AMP evidence points using the standard genome-wide calibration of Pejaver et al.^32^, whereas MAVE scores were calibrated using ExCALIBR^19^. Although these are distinct calibration methods applied to different types of evidence, both map their underlying scores to the same ACMG/AMP evidence-strength framework, ranging from −8 to +8^34,48^. Positive points indicate pathogenic evidence and negative points indicate benign evidence, with 0 points considered indeterminate and assigned no evidence in either direction. Evidence strengths were defined by the corresponding point values, with +1, +2, +3, +4, and +8 representing supporting, moderate, moderate+, strong, and very strong pathogenic evidence, respectively; corresponding negative values represent the analogous benign evidence strengths^34,48^. For clinical interpretation, VEP evidence is capped at −4 to +4^31,49^. For reclassification analyses, variants with cumulative evidence scores of ≤−7 were considered Benign and those with scores of −6 to −1 as Likely Benign, unless otherwise specified by Variant Curation Expert Panel (VCEP) rules ^34,48^.

### Multivariate hidden Markov model

Coldspots were identified using a two-state multivariate hidden Markov model (mvHMM) with hidden states Cold and Not-Cold, applied to each gene independently. All parameters were estimated once from a single labeled training gene (*BRCA1*) and then held frozen; no re-estimation was performed on target genes.

### mvHMM parameter estimation

Parameters were estimated from *BRCA1*, taking amino-acid positions 224–1366 as Cold and all remaining *BRCA1* positions as Not-Cold^10^. Initial state probabilities were approximated as the proportion of positions in each state **(Fig. 1c)**. Transition probabilities were estimated as the observed transition frequencies of the labeled *BRCA1* state sequence with Laplace smoothing **(Fig. 1c)**. Emissions were modeled as multivariate Gaussians, with the mean and standard deviation of each feature estimated separately within each state and off-diagonal covariance terms set to zero, such that features are conditionally independent given state **(Fig. 1d)**. The Cold state was defined as the state with the lower mean AlphaMissense score, consistent with the training labels. *BRCA2*, the only other gene with expert-defined coldspots adopted into VCEP guidelines^11^, was not used for training because EVE scores are missing for many variants, which prevented estimation of complete four-feature emission parameters from its labeled regions. *BRCA2* was therefore held out and used as an independent benchmark (Extended Data Fig. 5).

### mvHMM interval calling

For each gene, positions were ordered by residue number and the most likely state sequence obtained by Viterbi decoding^50^. Runs of consecutive Cold-state positions spanning fewer than 40 positions were reassigned to Not-Cold; the remaining runs are the reported coldspot intervals.

### Benchmarking metrics

To evaluate whether identified coldspot regions were enriched for benign variants relative to pathogenic variants, ORs, also referred to as diagnostic odds ratios^51^, were calculated for ClinVar and MAVE datasets, restricted to genes containing at least one predicted coldspot:

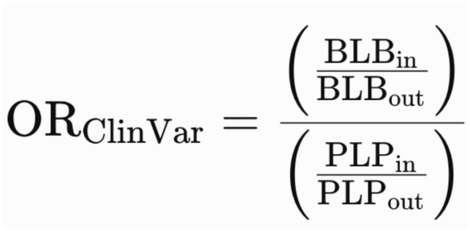

Where BLB and PLP represent the number of benign and pathogenic ClinVar variants, respectively. Subscripts “in” and “out” denote variants located inside versus outside predicted coldspots.

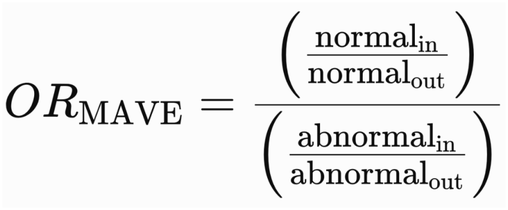

Where “normal” represents the number of MAVE-assayed amino acid substitutions classified as functionally normal based on at least supporting benign evidence according to ExCALIBR (≤ −1 points), whereas “abnormal” represents the number of MAVE-assayed amino acid substitutions classified as functionally abnormal based on at least supporting pathogenic evidence (≥ +1 points).

For both MAVE and ClinVar ORs, a Haldane-Anscombe correction (+0.5) was applied to all cell counts to avoid undefined or infinite odds ratios when a cell count was zero.

The negative likelihood ratio (LR^−^) for coldspots was calculated across all coldspot-containing genes as:

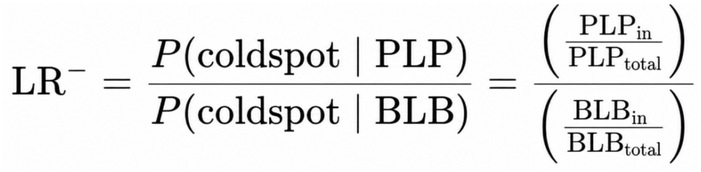

Resulting LR^−^ values were mapped to benign ACMG/AMP evidence strength categories using the quantitative OddsPath thresholds established by Tavtigian et al. (2018)^34^.

### Benchmarking segmentation methods

Coldspot detection by the mvHMM was compared against five other segmentation approaches. All methods operated on identically preprocessed feature tracks. The five methods were applied independently to each feature track, and the resulting per-feature coldspot calls were intersected to define consensus coldspot regions. Consensus cold regions spanning fewer than 40 residues were discarded.

- **Thresholding:** Each score profile was smoothed with a rolling window (using a Gaussian filter with (σ = 5), and contiguous regions with smoothed scores falling at or below 0.4 were classified as coldspots.
- **CUSUM:** Coldspots were identified using a two-sided cumulative-sum (CUSUM) procedure^52^. For each position, the method accumulated deviations of the score below the gene-level mean, subject to a slack parameter of 0.1. Forward and reverse cumulative sums were calculated to identify sustained low-scoring regions, which were classified as cold when both cumulative statistics exceeded a threshold of 1.0.
- **LRT:** Profiles were recursively partitioned using a likelihood-ratio test (LRT) to identify candidate change-points ^53^. For each candidate split, the likelihood of the unsplit segment was compared with that of the two resulting segments, with candidate breakpoints constrained to leave at least 40 observations on either side. The most significant split was recursively evaluated within the resulting subsegments until no additional split reached the significance threshold (*p* < 0.001). Each resulting segment was classified as cold if its mean score was below 0.4.
- **PELT:** Global change-points were identified using Pruned Exact Linear Time (PELT) dynamic programming, which optimizes a Radial Basis Function cost function using a penalty parameter of 3 across all candidate segmentations simultaneously^54^. Segments with mean scores below 0.4 were labeled cold.
- **KDE:** A one-dimensional Gaussian kernel density estimator (KDE) was used to identify regions with a high spatial concentration of low-scoring positions^55^. Residues scoring above 0.4 were ignored (weight = 0), while those below 0.4 were assigned a weight proportional to their severity (0.4 - score). Contiguous regions where the resulting min-max normalized density curve exceeded 0.5 were identified as coldspots.

### Benchmarking against previously reported coldspot detectors and predicted disorder

mvHMM coldspots were benchmarked against three alternative strategies for defining regions enriched for benign variation. To ensure consistent comparison, we retained only transcripts that mapped to the AlphaMissense canonical transcript reference; all others were excluded.

- **Missense constraint regions (MCRs).** Regional missense constraint modeling assumes that purifying selection depletes pathogenic missense variants from population databases in functionally critical regions, whereas subgenic regions harboring observed missense variation at or above expectation under a neutral mutational model are unconstrained and enriched for benign variation. Using MCR data published by Wang et al. (derived using gnomAD v4.1 data)^4^, subgenic regions are categorized by their observed-to-expected (OE) ratio: regions with OE < 0.6 are defined as constrained MCRs (mutational hotspots), whereas regions with OE ≥ 1 are defined as unconstrained MCRs and evaluated as a comparator for benign-enriched regions. MCRs were retained only from genes containing at least two MCRs, such that the constraint of a region is defined relative to at least one other region of the same gene.
- **Low Risk Regions (LRRs).** LRRs utilize biobank population sequencing data and clinical diagnostic distributions to delineate regional intervals within cancer-associated genes that are characterized by reduced disease risk among individuals carrying variants in these regions. LRRs were obtained from Fife et al.^13^.
- **HCSeer2.** HCSeer2 is a deep learning framework that uses multimodal genomic features to predict exome-wide variant hotspots and coldspots. The 505 genes from its training set^12^ were excluded from evaluation. Precomputed regions were obtained from Xia et al.^20^

To prevent circularity from training, *BRCA1* was excluded from all evaluation metrics for the mvHMM.

### Benchmarking against alternative mvHMM training sets

To assess how the choice of training coldspots affects mvHMM performance, we trained the model using three alternative sources of coldspot labels in addition to the *BRCA1* exon 10 coldspot. All other aspects of the method were held constant, including the feature tracks and preprocessing, the four-dimensional emission model (AlphaMissense, ESM-1b, EVE and phyloP), with EVE marginalized for genes lacking EVE scores, the frozen Gaussian emission and transition parameterization, Viterbi decoding, and the 40-residue minimum coldspot length. Each model was evaluated after excluding its training genes.

- **ClinVar-defined coldspots.** Regions were identified with a PLP variant density ≤0.09% and at least 30 BLB variants. Genes containing fewer than 10 PLP variants across the full gene were excluded before scanning. Qualifying regions were identified by a sliding-window procedure and retained as non-overlapping intervals [105 intervals across 69 genes].
- **SGE-defined coldspots.** Intervals were estimated from published saturation genome editing function scores as contiguous stretches in which variants scored as functionally normal: *BARD1* residues 150–400 and *BAP1* residues 275–625.
- **Unconstrained MCRs.** MCRs with OE ≥ 1 were used as training labels [690 intervals across 533 genes].

### mvHMM parameterization and segmentation

We systematically evaluated alternative choices for the mvHMM parameterization and coldspot segmentation to establish the final FROST configuration.

First, we compared FROST, in which all model parameters are estimated once from the labeled *BRCA1* training sequence and held constant across genes, with alternatives that re-estimate parameters from the disease-associated genes themselves (**Extended Data Fig. 2a**). In the semi-supervised model, FROST’s emission distributions were kept fixed and the start and transition probabilities were re-estimated by Baum–Welch across all genes. In the unsupervised model, all parameters were estimated by Baum–Welch without *BRCA1* labels; fitting the same model by variational Bayes gave near-identical results. Each model was then applied to every gene, and coldspots were called from the resulting state sequences. We next evaluated five emission distributions (Gaussian with independent features, as in FROST; Gaussian with correlated features; Student’s t; beta; and a two-component Gaussian mixture) while holding the remaining model components constant (**Extended Data Fig. 2b**). Finally, we compared Viterbi decoding, which identifies the single most probable state sequence, with posterior decoding, which assigns the most probable state independently at each position (**Extended Data Fig. 2c**)^50^.

For each parameterization, emission distribution, and decoding strategy, we quantified performance using OR_ClinVar_ and OR_MAVE_, restricting evaluation to genes containing at least one predicted coldspot and excluding *BRCA1* where applicable. We further evaluated gap closure by merging adjacent coldspot calls separated by gaps of increasing length (5, 10 and 20 amino acids) and assessing the resulting intervals (**Extended Data Fig. 2d**).

We next evaluated the minimum length required for a sequence of consecutive Cold-state positions to be classified as a coldspot. Candidate minimum lengths were applied to the Viterbi state sequences, and each resulting segmentation was evaluated for ClinVar enrichment and the proportion of amino acid positions classified as coldspots (**Extended Data Fig. 3**). Based on these comparisons, the final FROST configuration used the frozen-parameter Gaussian mvHMM, the four-feature input representation (AlphaMissense, ESM1b, EVE and phyloP), Viterbi decoding, no gap closure, and a minimum coldspot length of 40 residues.

### ClinGen analysis

To assess how coldspot evidence performs in clinical practice, we further validated our approach using the Clinical Genome Resource (ClinGen) and VCEP annotations from the ClinGen Evidence Repository^36^. For the ClinGen analysis, we excluded both *BRCA1* (used in model training) and *BRCA2*, as both genes already have regional coldspot evidence incorporated into their VCEP guidelines^11^.

## Data availability

Two complementary files covering 2,749 disease-associated genes are available on Zenodo (https://doi.org/10.5281/zenodo.24398228). The first, variant_level_coldspots.csv.gz, contains per-missense-variant annotations. These include position-level feature scores (AlphaMissense, EVE, ESM1b, phyloP, and AlphaFold pLDDT), variant-level prediction scores (AlphaMissense, REVEL, and MutPred2), Pfam domains, ClinVar classifications, MAVE functional assignments, and coldspot annotations from the primary mvHMM model. This dataset supports reproduction of the analyses presented here. The second, regional_coldspots.tsv, lists the predicted coldspot regions with their protein and genomic (GRCh38) coordinates. Coldspot region- and variant-level datasets are also available through the IGVF Data Portal under prediction set accession IGVFDS2458UXKT.

To facilitate exploration of these predictions across the broader set of clinically relevant genes, FROST predictions are available at https://predictmd.org/. Users can search for individual genes and interactively explore predicted coldspots across the protein sequence, with options to display the annotated protein domains. Hovering over predicted regions provides their exact genomic and amino acid coordinates, enabling users to readily identify regions of interest (**Fig. 7b**).

Precomputed scores were retrieved from their respective public repositories:

- AlphaMissense (https://alphamissense.hegelab.org/)
- EVE (https://pop.evemodel.org/)
- ESM1b (https://huggingface.co/spaces/ntranoslab/esm_variants)
- phyloP100way (http://hgdownload.cse.ucsc.edu/goldenPath/hg38/phyloP100way/)
- MutPred2 (https://data.igvf.org/prediction-sets/IGVFDS9291TRGS/)
- REVEL (https://sites.google.com/site/revelgenomics/)

Domain definitions were extracted from Pfam track for hg38: https://hgdownload.soe.ucsc.edu/goldenPath/hg38/database/ucscGenePfam.txt.gz.

Cancer hotspots ^24–26^ were downloaded from: https://www.cancerhotspots.org/#/home.

## Code availability

The coldspot detection framework (FROST) is publicly available at https://github.com/mariam16548/FROST and the version used in this study (v1.0.0) is archived on Zenodo (https://doi.org/10.5281/zenodo.24490374).

## Extended Data Figures

**Extended Data Fig. 1:**
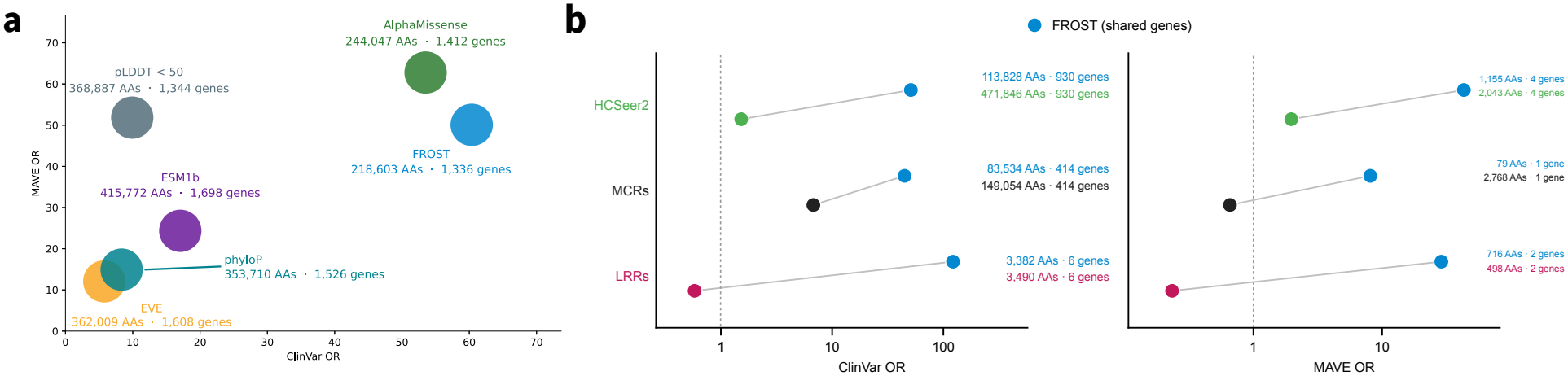
FROST outperforms single-feature models, disorder alone and existing coldspot methods. (a) Enrichment for benign relative to pathogenic variation inside versus outside predicted coldspots, quantified as ClinVar OR (BLB vs PLP, *x* axis) and MAVE OR (functionally normal vs abnormal determined by ExCALIBR^19^, *y* axis; **Methods**). Each point represents one coldspot-calling method. FROST integrates all four features simultaneously; the four single-feature models (AlphaMissense only, ESM1b only, EVE only, phyloP only) are univariate HMMs fitted independently to each feature using the transition and emission parameters frozen from *BRCA1*, and so differ from the primary model only in the number of input features. pLDDT only is the sole non-HMM method, in which contiguous runs of at least 40 residues with AlphaFold pLDDT below 50 were called cold. All methods used a 40-residue minimum interval length. Point size is proportional to gene coverage, the number of genes with at least one predicted coldspot. Odds ratios were calculated across genes containing at least one predicted coldspot for the corresponding method. *BRCA1* was excluded from the HMM-based methods, which derive their parameters from it. (b) ClinVar (left) and MAVE (right) odds ratios (ORs) for FROST (blue) versus HCSeer2 (green), unconstrained MCRs (black) and LRRs (red), restricted to genes with coldspots called by both methods. Lines connect paired estimates. Annotations give the number of coldspot residues (AAs) and genes. The x axes are log-scaled, and dashed lines mark OR = 1.

**Extended Data Fig. 2:**
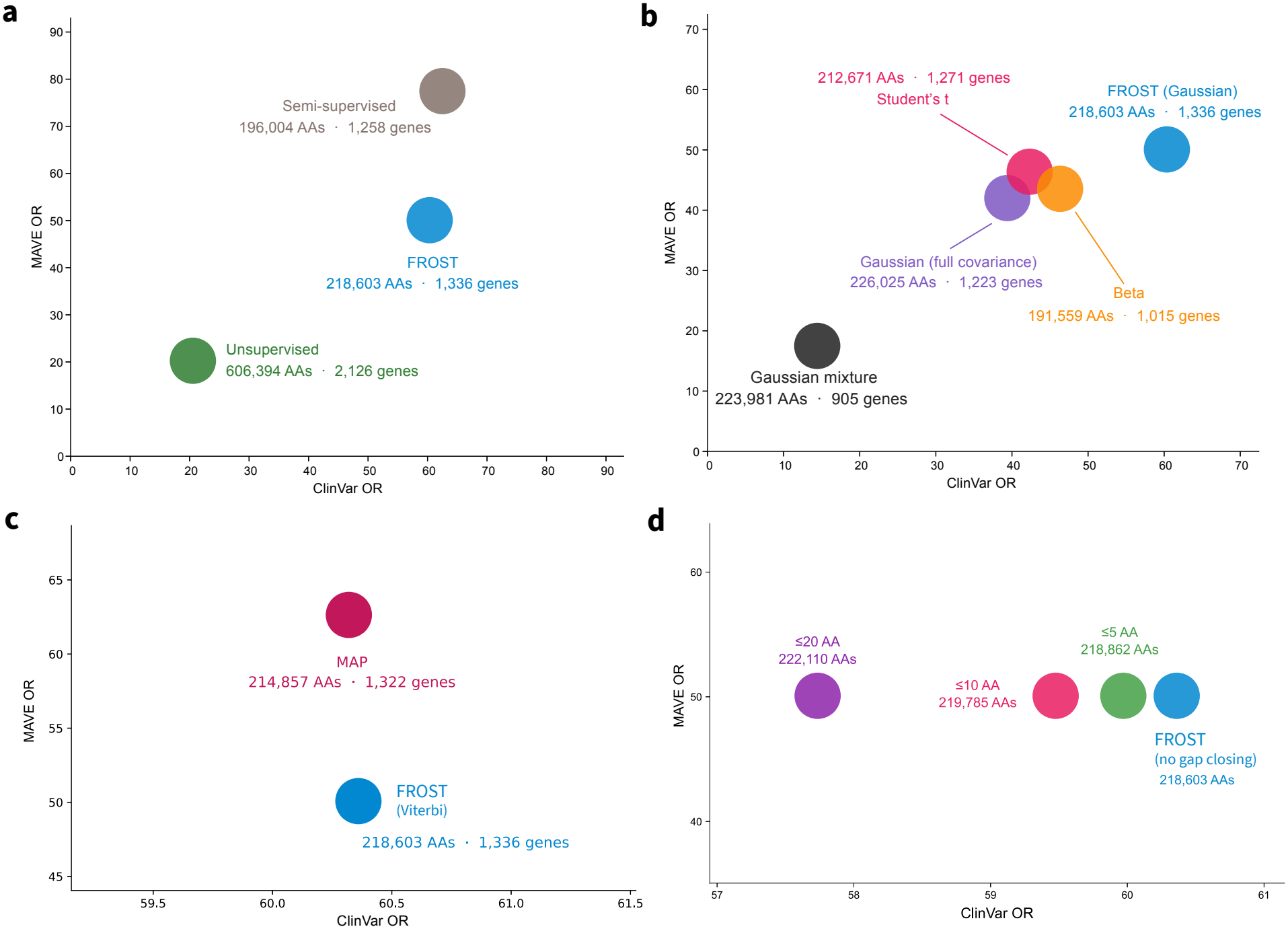
FROST coldspot detection is robust to parameter estimation, emission model, decoding strategy and interval merging. Each point is one coldspot-calling method, positioned by the odds ratio of a variant inside a coldspot being benign rather than pathogenic relative to outside, such that values above 1 indicate depletion of pathogenic variation within coldspots. Odds ratios were computed from ClinVar classifications (BLB vs PLP; ClinVar OR, x axis) across genes with at least one coldspot, and from ExCALIBR functional classifications (normal vs abnormal; MAVE OR, y axis; Methods) across genes with at least 10 functionally classified positions within coldspots, with the Haldane–Anscombe correction. *BRCA1*, the training gene, is excluded from all metrics. Unless stated otherwise, coldspots are Viterbi-decoded runs of at least 40 amino acids and annotations give amino acids within coldspots and number of genes. a) Parameter-estimation schemes. FROST estimates all parameters once from the labelled BRCA1 interval (residues 224–1,366). Semi-supervised keeps the FROST emission distributions and re-estimates start and transition probabilities by Baum–Welch across target genes. Unsupervised estimates all parameters by Baum–Welch without *BRCA1* labels, retaining the best of five k-means initializations. Fitting the same model by variational Bayes gave identical odds ratios (OR_ClinVar_ 20.56, OR_MAVE_ 20.26) and gene coverage (2,126 genes), differing only in total coldspot length (606,424 vs 606,394 amino acids), and is not shown. All models use diagonal covariances, and the coldspot state is the state with the lower mean AlphaMissense score. b) Emission distributions, with features, training interval and transition probabilities held constant: Gaussian with independent features (FROST), Gaussian with full covariance, Student’s t, beta and a two-component Gaussian mixture. c) Coldspots were called from the mvHMM posterior by two strategies: Viterbi decoding (single most likely state path; blue), used throughout the main text, and posterior/MAP decoding (per-position marginal maximum; magenta). d) Gap closing for FROST: coldspots without merging and after merging coldspots separated by at most 5, 10 or 20 amino acids.

**Extended Data Fig. 3:**
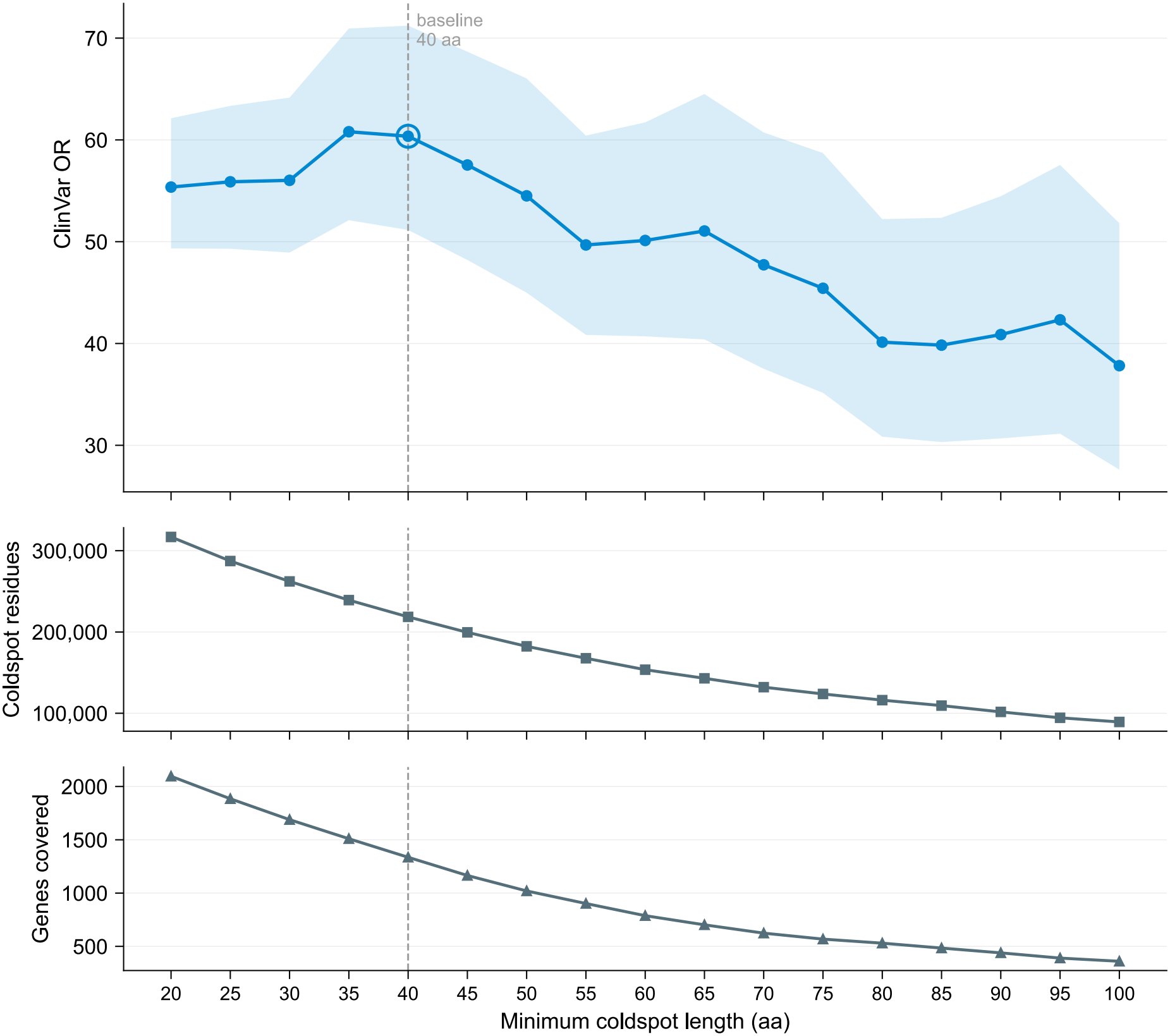
Effect of minimum coldspot length on coldspot detection. Coldspots were called with FROST across minimum interval lengths from 20 to 100 amino acids in 5-residue increments, with all other parameters held fixed. Panels share a common x axis. **Top**, ClinVar OR (BLB vs PLP, blue); points show the point estimate and the shaded band the 95% confidence interval (Haldane–Anscombe correction, Woolf interval). **Middle**, total amino-acid positions called cold across target genes. **Bottom**, number of genes with at least one called coldspot. The dashed rule and ringed point mark the 40-aa setting used throughout the paper. *BRCA1* is excluded from all metrics as the training gene.

**Extended Data Fig. 4:**
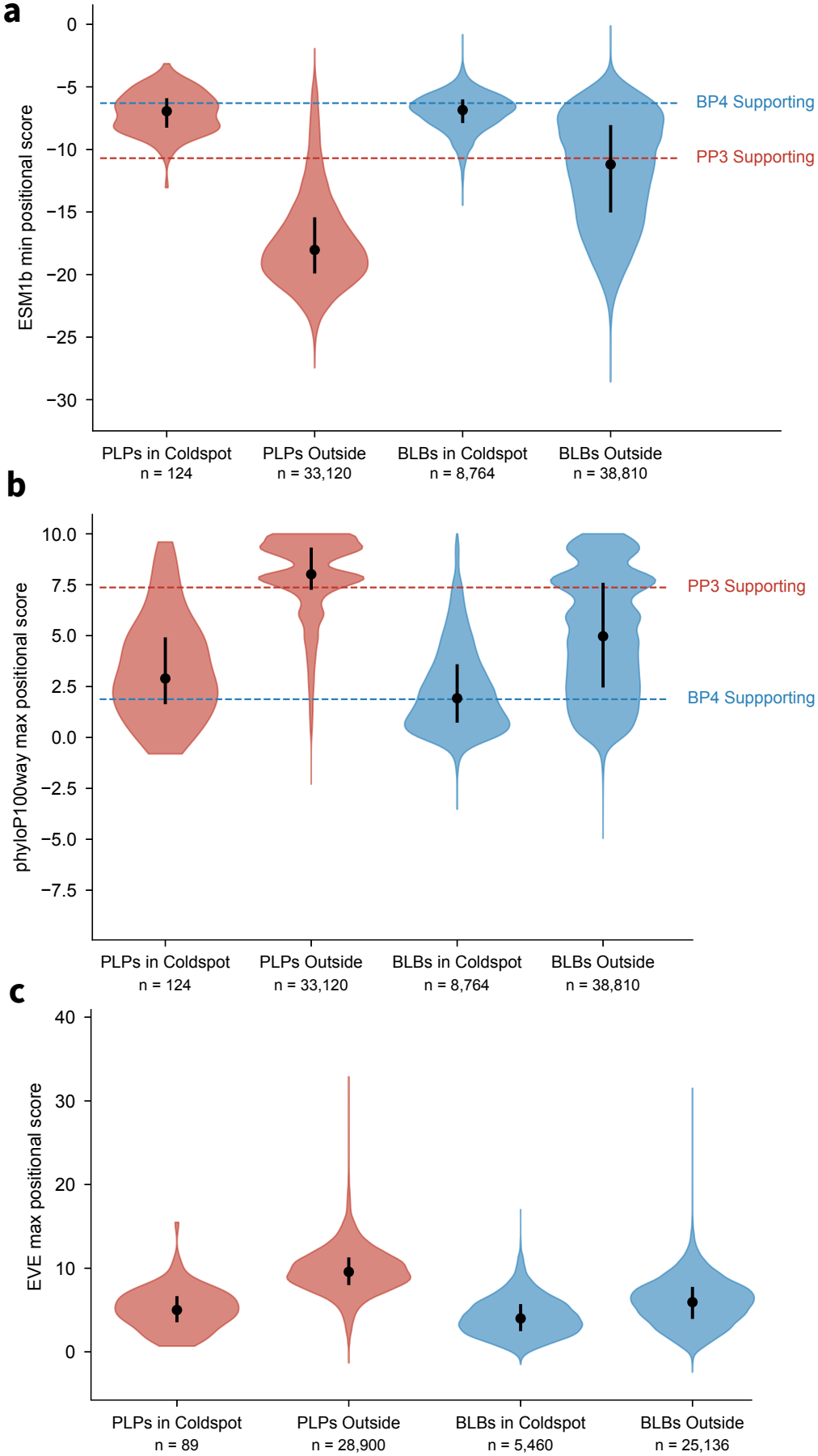
Feature score distributions for ClinVar control variants inside and outside coldspots for ESM1b, PhyloP and EVE. Distributions of per-position ESM1b (a), phyloP-100way (b) and EVE (c) scores for ClinVar pathogenic/likely pathogenic (PLP, red) and benign/likely benign (BLB, blue) missense variants, split by whether the variant falls inside or outside a predicted coldspot, across all genes containing at least one coldspot. Scores are the most deleterious value observed across all possible substitutions at each position (Methods); ESM1b is shown on its native scale, in which lower values indicate greater predicted deleteriousness. Violins show the full distribution; points and vertical bars indicate [medians and interquartile ranges]. Dashed lines mark the calibrated thresholds for pathogenic-supporting (red, “PP3 Supporting”) and benign-supporting (blue, “BP4 Supporting”) evidence^32^. Group sizes are given below each violin. *BRCA1* excluded.

**Extended Data Fig. 5:**
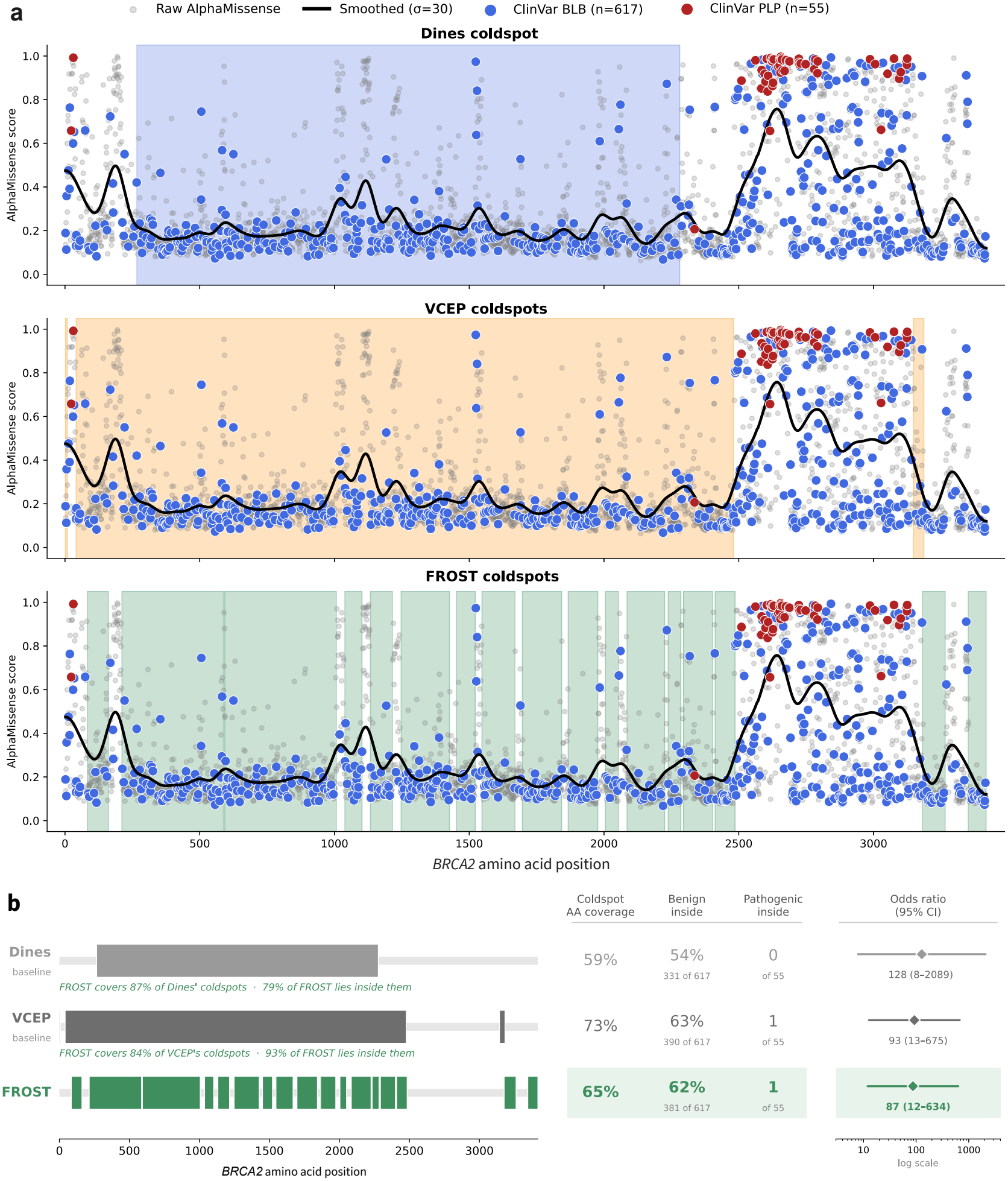
Comparison of Dines, VCEP and FROST coldspots in BRCA2. (a) AlphaMissense scores across *BRCA2*, with coldspots identified by Dines et al.^10^ (top), VCEP^11^ (middle) and FROST (bottom) highlighted. Grey points represent raw AlphaMissense scores; blue and red points indicate ClinVar benign/likely benign (BLB; n = 617) and pathogenic/likely pathogenic (PLP; n = 55) variants, respectively. The black line shows smoothed scores. (b) Coldspot locations, amino acid coverage, ClinVar variant counts within coldspots and odds ratios (ORs; 95% CI) for each method. Higher ORs indicate greater enrichment of benign variants.

**Extended Data Fig. 6:**
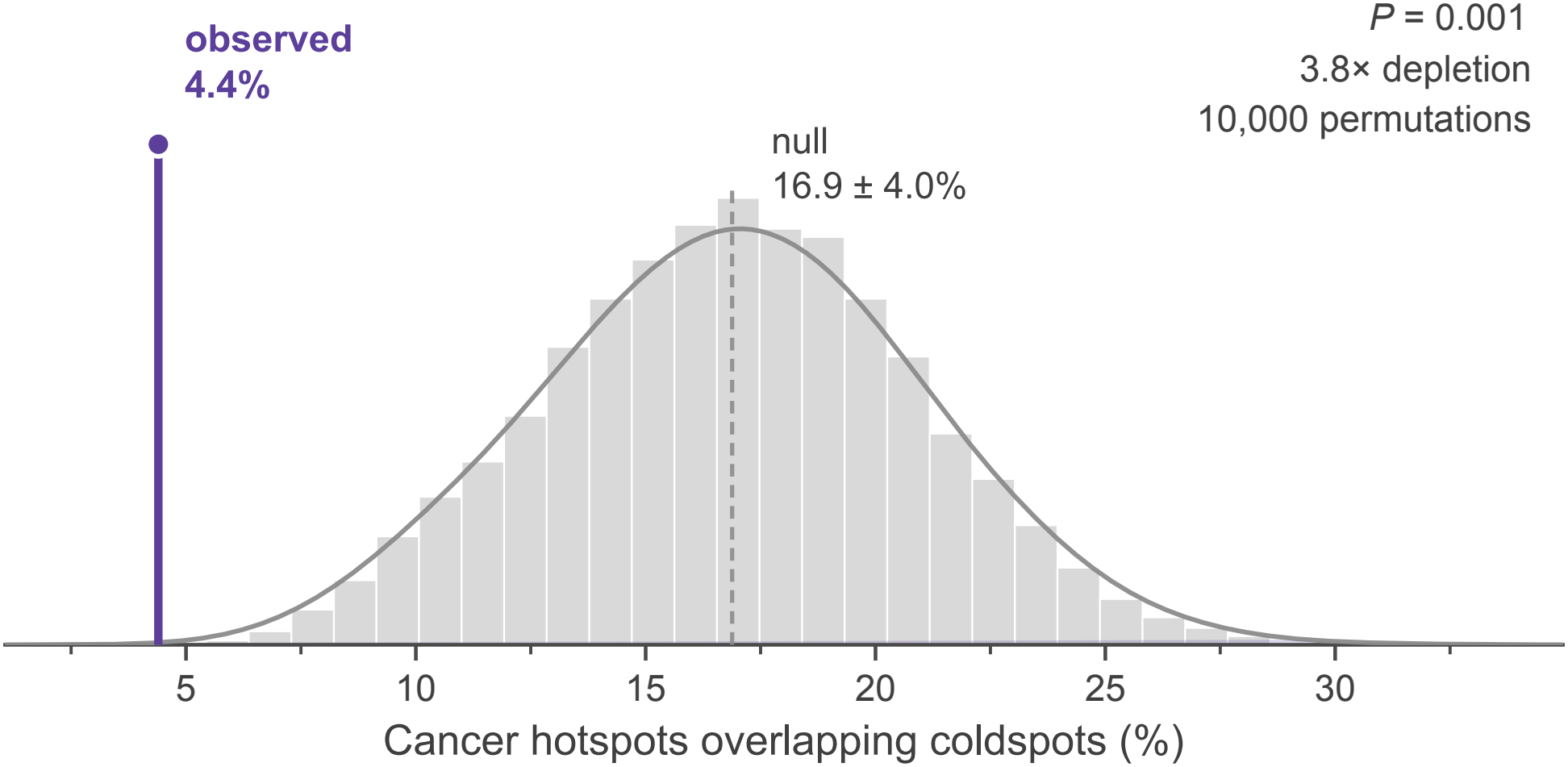
Cancer hotspot variants do not overlap coldspots. Permutation test comparing the observed overlap between coldspot positions and 432 cancer hotspot residues ^24–26^ (purple, 4.4%, 19 residues) with a null distribution generated by randomly relocating each coldspot segment within its corresponding gene. The number and length of coldspot segments were held fixed, as were gene boundaries, across 10,000 permutations. The grey density shows the resulting null distribution with the vertical dashed line indicating the null mean (16.9%). The empirical *P* value is the proportion of permutations with overlap at least as extreme as the observed overlap.

**Extended Data Fig. 7:**
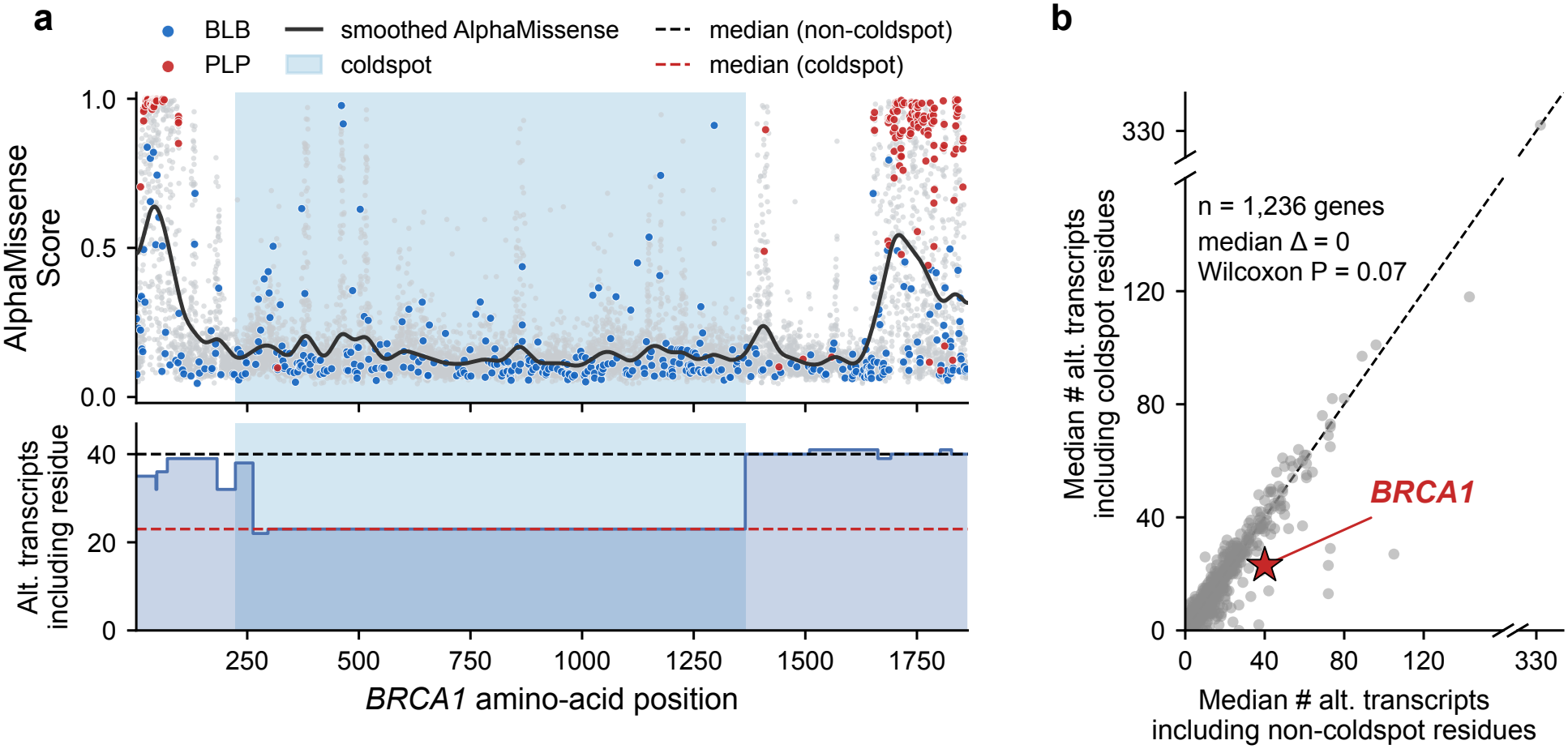
Alternative-transcript exclusion and coldspot enrichment. (a) AlphaMissense scores across *BRCA1*, with coldspots highlighted in blue. The lower panel shows the number of alternative transcripts containing each residue. Dashed lines indicate the median transcript counts for coldspot and non-coldspot residues. (b) Median number of alternative transcripts including coldspot versus non-coldspot residues for 1,236 coldspot genes with matched GENCODE transcripts. Each point is one gene, and the dashed diagonal marks equal representation. Points below the diagonal are genes whose coldspot residues are included in fewer alternative transcripts. Across genes, coldspot and non-coldspot residues did not differ in transcript representation (median Δ = 0; one-sided Wilcoxon signed-rank test, P = 0.07). *BRCA1* (red star) is shown for reference but excluded from the statistics, because it was the only gene used to train the model. Axes are broken to show one high-count gene.

**Extended Data Fig. 8:**
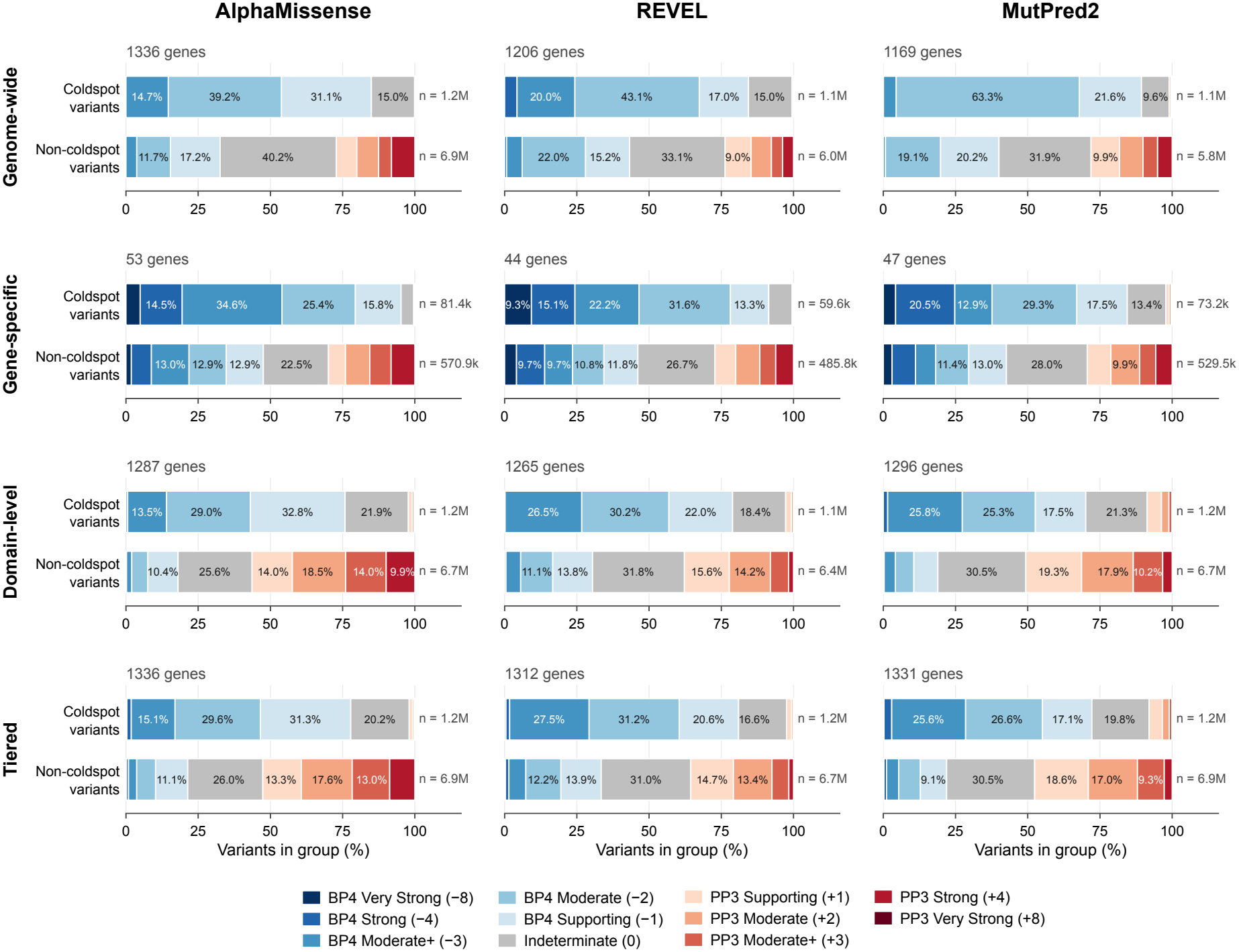
Distribution of VEP evidence strengths across calibration frameworks for three predictors. Distribution of evidence strengths assigned to missense variants by AlphaMissense, REVEL, and MutPred2 under the ClinGen-adopted genome-wide calibration^31,32^ and two newer calibration frameworks: gene-specific and domain-based^33^. For each framework, coldspot variants are compared with non-coldspot variants within the corresponding calibration set. The total number of variants in each group is indicated to the right of each bar, and gene totals are shown at the top of each plot. Variant and gene totals differ among predictors because genes without matching AlphaMissense transcripts are excluded. Genome-wide calibration includes all variants; the gene-specific analysis is restricted to genes with gene-specific thresholds, and the domain-based analysis to regions with available domain-based thresholds. Tiered calibration applies gene-specific thresholds where available, followed by domain-based thresholds, and genome-wide thresholds for remaining variants, as recommended by Chen et al^33^. Bars show the percentage of variants in each evidence strength category. Evidence categories range from BP4 Very Strong (−8 points) to PP3 Very Strong (+8 points), with indeterminate evidence (0 points) shown in gray; though VEP evidence is capped at Strong evidence for clinical interpretation.

**Extended Data Fig. 9:**
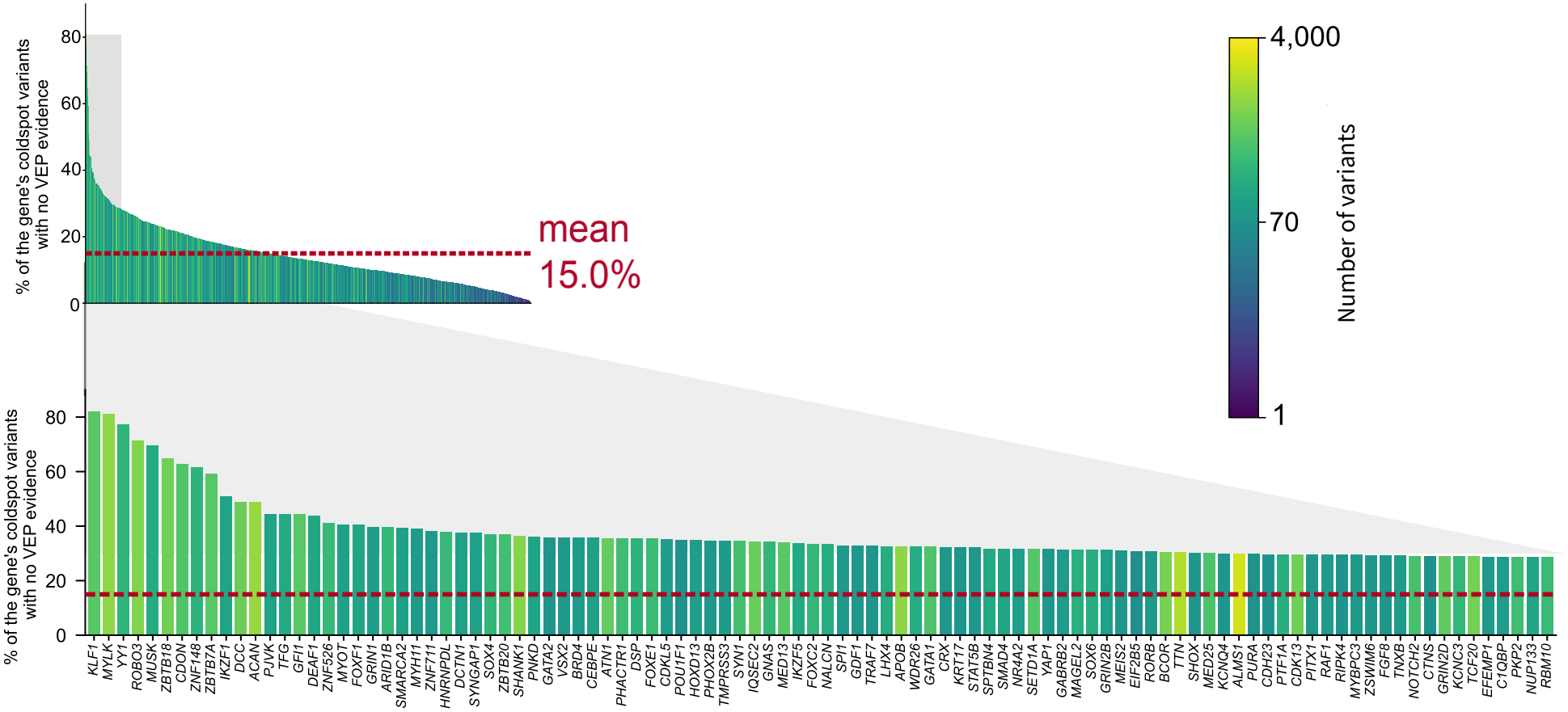
Per-gene coldspot coverage for variants receiving no VEP evidence. (a) Gene-level coverage of coldspot variation by AlphaMissense evidence across 1,336 genes. For each gene with at least one predicted coldspot, the percentage of its coldspot missense variants receiving indeterminate evidence (0 points) under the ClinGen-adopted genome-wide calibration^31,32^; genes are ranked by that percentage. Bar colour indicates the number of indeterminate variants underlying each bar, and the dashed line marks the pooled value across all genes. (b) The 100 highest-ranking genes from **a**, labelled.

## Funding

This work was supported by the following National Institutes of Health (NIH) National Human Genome Research Institute (NHGRI) awards: Impact of Genomic Variation on Function (IGVF) consortium center awards to D.M.F. and L.M.S. (Center for Actionable Variant Analysis, UM1HG011969) and to P.R. (Radivojac Center, U01HG012022), and an NHGRI Advancing Genomic Medicine Research award to D.M.F. and L.M.S. (R01HG013025). This research was also supported in part by the Intramural Research Program of the NIH. The contributions of the NIH author(s) are considered Works of the United States Government. The findings and conclusions presented in this paper are those of the author(s) and do not necessarily reflect the views of the NIH or the U.S. Department of Health and Human Services.

## Competing interests

Douglas M. Fowler is a member of the Alloz Bio scientific advisory board. The remaining authors declare no competing interests.

## Author contributions

This project was conceptualized by M.B., A.E.M. and L.M.S. The methodology was developed by M.B., A.E.M., S.F., D.M.F., P.R. and L.M.S. Software, validation, investigation and data curation were carried out by M.B. Formal analysis was performed by M.B., S.F. and P.G. Resources were provided by M.B., J.S. and L.M.S.; J.S. added the coldspot predictions to PredictMD. Visualizations were produced by M.B., A.F.R. and D.M.F. The original manuscript was drafted by M.B. and L.M.S. The manuscript was reviewed by all authors and edited by M.B., A.E.M., A.F.R., S.D.M., D.M.F., P.R. and L.M.S. The project was supervised by S.D.M., D.M.F., P.R. and L.M.S., and administered by L.M.S. Funding was acquired by P.R. and L.M.S.

